# Cholinergic signaling promotes neuroendocrine features and tumorigenesis of small cell lung cancer

**DOI:** 10.64898/2026.12.10.773016

**Authors:** Rachel A. Davis, Eleena Sherman, Garrett Scarpa, Shamsuddin A. Bhiyan, Mikaela Taylor, Jaeho Kim, Jalena Dinh, Kaylee Gentry, Emily Anderegg, Meghan Pinter, Hannah Hoffman, Alexis Franklin, Hannah C. Farnsworth, William Renthal, Humsa S. Venkatesh

## Abstract

Small cell lung cancer (SCLC) is an aggressive malignancy whose neuroendocrine plasticity contributes to therapy resistance and disease progression, yet the microenvironmental cues that govern this cellular state remain poorly understood. SCLC is thought to arise from pulmonary neuroendocrine cells, sensory cells that reside in rare, specialized clusters called neuroepithelial bodies (NEBs) in close contact with peripheral nerves. Neural regulation of tumor biology has emerged across several malignancies, but whether specific nerve populations shape tumor cell state remains unknown. We previously demonstrated that unilateral vagotomy of a genetically engineered mouse model dramatically suppressed SCLC development, implicating the vagus nerve in tumor initiation. Here we define the role of cholinergic vagal signaling in maintenance of the neuroendocrine (NE) phenotype and early SCLC malignant transformation, using *in vivo* models together with *in vitro* co-culture systems. Co-culture with cholinergic neurons drove a pronounced shift toward an NE cell state in SCLC cells at the transcriptional, protein, electrical, and morphological levels, while disrupting this axis *in vivo* shifted tumors away from this state. Histological analysis demonstrated that cholinergic fibers were enriched in larger NEBs and in those that transformed into early SCLC lesions. Pharmacological blockade of nicotinic signaling disrupted NEB architecture and suppressed tumor progression, whereas inhaled nicotine, a non-mutagenic nicotinic agonist, was sufficient to accelerate the transition of genetically primed PNECs into SCLC. Together, these findings identify nicotinic cholinergic signaling as a regulator of neuroendocrine cell state, linking neural input to both tumorigenesis and the neuroendocrine programs that define this disease.

## Introduction

The nervous system has emerged as a critical regulator of malignant disease across a multitude of cancer types. Importantly, it is becoming increasingly clear that distinct neuronal subpopulations play varied roles in disease progression, depending on tumor and tissue type. Small cell lung cancer (SCLC) is an aggressive and lethal neuroendocrine malignancy, characterized by a near-universal loss of the tumor suppressor genes *Rb1* and *Trp53*, as well as frequent hyperactivation of *Myc* genes^1^. It is widely accepted that SCLC initiates from pulmonary neuroendocrine cells (PNECs)^2,3^, which are rare, specialized cells in the lung that translate environmental cues into electrical signals to drive hormone release, with basal cells having also been recently suggested as an additional SCLC cell of origin^4^. Neuroendocrine (NE) plasticity is a hallmark of SCLC pathology and hijacking of NE cell features has been demonstrated to promote SCLC progression^5–8^.

A key characteristic of normal NE cell biology within the lung is direct communication with the vagus nerve^9–11^, which consists primarily of sensory (afferent) and parasympathetic cholinergic (efferent) nerve fibers^12^. Consistent with this, we recently demonstrated that vagal innervation is critical to SCLC pathogenesis^13^, adding to an emerging body of literature suggesting nerves are an important component of the SCLC tumor microenvironment in the lung and brain^7,13–15^. Which neural subpopulation mediates this dependency, however, remains unknown. Both PNECs and SCLC cells express acetylcholine receptors (AChRs)^7,13,16–18^, making cholinergic efferents an attractive candidate — yet the role of cholinergic signaling in either normal NEB development or malignant SCLC has yet to be explored. While cancer neuroscience has largely focused on the role of neuronal activity in mediating disease progression, here we show that parasympathetic cholinergic nerves act as direct regulators of neuroendocrine identity and early malignant transformation in SCLC.

### Innervation patterns in SCLC

To interrogate SCLC innervation at the whole-organ level, we used the *RPR2*-*mTmG* genetically engineered mouse model, in which intratracheal inhalation of adenoviral Cre virus drives conditional deletion of *Rb1*, *Tp53*, and *Rbl2* and simultaneous activation of the *R26^mT/mG^* reporter^19^, such that all tumors endogenously express GFP. Whole lungs from tumor-bearing mice were cleared and co-stained for tumor and nerve fibers. Three-dimensional reconstruction revealed that tumors grow predominantly along heavily innervated regions of the lung, primarily the airways (Figure 1a). Within individual lungs, increased innervation was observed in tumor-burdened airway regions relative to tumor-free airways of the same animal (Figure 1b), indicating that this heightened innervation is tumor-induced rather than a property of the lung as a whole. Further two-dimensional histological analysis of tumor-burdened airways confirmed neuronal remodeling, as assessed by increased cumulative neurite length and branch points relative to airway length (Figure 1c-d, S1a). These results not only identify nerves as a consistent presence within the SCLC microenvironment, supporting previous reports ^7,13,14^, but also suggest a potential functional role of increased nerve density in the development of SCLC.

**Figure 1:**
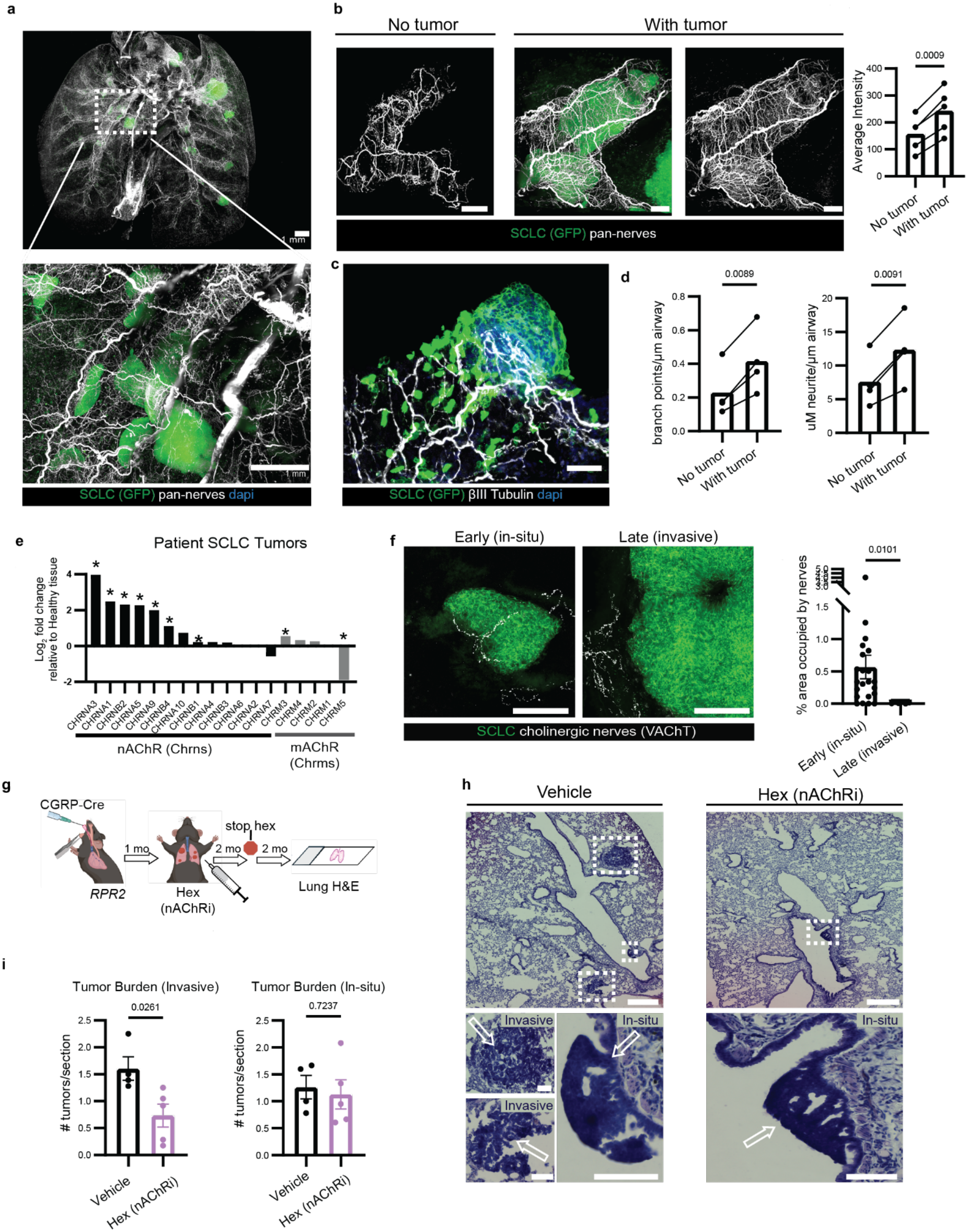
Cholinergic innervation regulates early SCLC development. **a)** Three dimensional reconstruction of whole, cleared lung of *RPR2* mice stained for SCLC tumors (GFP, green) and pan-nerves (βIII-tubulin/Peripherin, white) (top) with zoomed in portion (bottom; scale bar = 1 mm). **b)** Representative images of airway sections from cleared lungs stained for tumors (green) and pan-nerves (white; scale bar = 200 μm) comparing airways with and without tumors, quantified by fluorescent intensity of nerves per airway, averaged per mouse (n=5 animals). **c)** Representative immunofluorescent images of SCLC tumor growing along an airway, stained for tumor (green) and pan-nerves (βIII-tubulin, white; scale bar = 50 μm). **d)** Comparison of neurite structure between tumor-free and tumor-burdened airway segments quantified by branch points (left) and cumulative neurite length (right), both normalized to airway length (n= 4 animals/condition). **e)** Quantification of AChR gene expression between patient SCLC tumors and matched adjacent normal lung tissue (from single-cell sequencing dataset PRJCA006026); data shown as log_2_ fold change of transcripts in tumor relative to healthy tissue; genes which are significantly changed (p. adj <0.05) are denoted with a star. **f)** Representative histological images of early/*in situ* and late/invasive SCLC tumors (green) stained for cholinergic nerve fibers (VAChT, white; left, scale bar = 100 μM), and quantification of tumor innervation calculated by percentage of tumor area occupied by nerve fibers (n=22 *in situ* tumors, n=6 invasive tumors). **g)** Experimental paradigm for treatment of *RPR2* mice with nAChR inhibitor, hexamethonium bromide (hex). **h)** Representative H&E images of lungs taken from vehicle-treated (left) and hex-treated (right) *RPR2* mice (scale bar = 500 μM); zoomed-in regions below with invasive or *in situ* tumors are labeled below (scale bar = 100 μM), white arrows indicate tumors. **i)** Quantification of invasive tumor burden (left) and *in situ* tumor burden (right) comparing vehicle-treated and hex-treated mice, quantified by number of tumors per lung section (n=4 vehicle, n=5 hex animals). Analysis with paired t-test used in **b** and **d**, Mann-Whitney-U test used in **f**, and unpaired t-test used in **i**.

### Cholinergic nerves are a dynamic component of the SCLC tumor microenvironment

The lung is innervated by multiple neural populations, of which only sympathetic nerves have been demonstrated to directly and functionally interact with SCLC cells^14^. We previously demonstrated a critical role of the vagus nerve in SCLC formation^13^, which predominantly contains sensory afferents and parasympathetic cholinergic efferents. As peptidergic sensory neurons, which are often involved in nociception, have recently been identified as having tumor-regulating roles across numerous malignancies^20–29^, we first assessed the role of these sensory nerves in SCLC development. Thus, prior to tumor induction, we administered resiniferatoxin (RTX) to ablate TRPV1+ nociceptors within our previously utilized *RPR2* mouse model (*Rb1^fl/fl^, Trp53^fl/fl^*, and *Rbl2^fl/fl^*) (Figure S2a). Consistent with the known action of systemic RTX across sensory ganglia, including the dorsal root ganglia (DRG) and the vagal nodose-jugular ganglia^30^, reduced TRPV1 staining was observed in the ganglia of RTX- versus vehicle-treated mice (Figure S2b). Five months after treatment, histological analysis revealed no significant difference in tumor burden between RTX and vehicle-treated mice (Figure S2c), suggesting that TRPV1+ sensory nerves are unlikely to account for the vagal dependency of SCLC. Because RTX spares the TRPV1-negative vagal afferent populations, we cannot exclude a contribution from other sensory subtypes.

We next shifted our investigation of the neural influences in SCLC to cholinergic signaling, the other primary functional component of the vagus nerve. To determine whether SCLC cells express the receptors required for cholinergic signaling, we interrogated a publicly available RNA sequencing dataset of SCLC patient tumors and healthy tissue (PRJCA006026)^31^. Consistent with previous studies^7,13,17,32,33^, human SCLC samples expressed high levels of several acetylcholine (ACh) receptor subunits. Importantly, AChR expression was dominated by nicotinic (nAChR) rather than muscarinic receptors, with many nAChR subunits significantly upregulated relative to healthy tissue (Figure 1e), underscoring the link between nicotine and SCLC.

We next assessed the presence of cholinergic nerves across stages of SCLC development. Staining for vesicular acetylcholine transporter (VAChT), to mark cholinergic nerve fibers, revealed abundant cholinergic innervation of early, *in situ* tumors and little to no cholinergic innervation of late-stage tumors invading away from tumor airways, in alignment with previous work^13^ (Figure 1f). Cholinergic input thus represents a feature of the early tumor microenvironment, pointing to a role in initiation rather than established disease. Notably, sympathetic innervation of SCLC has been reported to increase with tumor stage^14^, placing the two autonomic populations at opposite ends of disease progression and pointing to a shift in the dominant neural input as tumors advance. This early window has gone largely unexamined, as nicotinic cholinergic activity in SCLC has historically been studied in late-stage disease malignancy such as treatment resistance and metastasis^32–39^.

Given the enrichment of nAChRs in patient samples, we focused our studies on nicotinic cholinergic activity, assessing its contribution to SCLC pathogenesis with the pharmacological nAChR inhibitor hexamethonium bromide (hex). With the protracted timeline of tumor development within our *RPR2* model, animals were treated with either hex or vehicle for two months following tumor induction and subsequently allowed to grow out for an additional two months (Figure 1g). Following lung histology, tumors were classified as either constrained to the airways and indicating early SCLC lesions (*in situ*), or expanding into the lung parenchyma and indicating advanced tumor progression (invasive; Figure 1h)^40^. Histological analysis at the endpoint revealed a significant reduction in tumor burden of late (invasive) tumors treated with hex when compared to vehicle treated controls, with no change to early *(in situ* tumors) (Figure 1h-i). This pattern is consistent with cholinergic signaling during early initiation; lesions arising during the treatment window were suppressed, reducing the invasive pool at endpoint, while tumors initiating after drug withdrawal repopulated the *in situ* compartment. Together, these findings implicate cholinergic signaling as an early microenvironmental input supporting SCLC initiation.

### Cholinergic nerves regulate NEB architecture in the healthy and diseased state

SCLC is thought to arise largely from pulmonary neuroendocrine cells (PNECs)^2,3^, which cluster at airway branchpoints to form neuroepithelial bodies (NEBs)^41^. NEBs are known to communicate with, and be directly innervated by, sensory nerve fibers, however the extent of NEB-cholinergic nerve interaction has yet to be fully elucidated^9–11,42^. After evaluating the role of cholinergic signaling in SCLC development, we next asked whether modulation of this signaling axis also affected healthy NEB dynamics. Because NEBs are rare and sparsely distributed, we turned to a publicly available murine single-cell lung dataset in which PNECs had been enriched (GSE252735^11^). Analysis of this dataset confirmed expression of ACh receptors^16,43^ within PNEC cells (Figure S3a).

To functionally assess the role of vagal cholinergic nerves in normal NEB development, we first performed a unilateral cervical vagotomy or sham operation in healthy, non-tumor bearing mice (Figure 2a). Within the sham condition, we found approximately 50% of NEBs were in direct contact with cholinergic nerve fibers, defined as within 2 μm of a cell body within the NEB (Figure 2b). Further, cholinergic nerve-innervated NEBs were found to be significantly larger than those that were not innervated by these fibers (Figure 2c-d). To test whether this association reflects a causal contribution of cholinergic input to NEB size, we compared vagotomized to sham animals. One month after vagotomy, we observed a significant decrease of cholinergic fiber innervation within the local NEB niche (Figure 2e-f). Accordingly, vagotomy resulted in a significant reduction of NEB size compared to sham-manipulated animals (Figure 2g). As the vagus carries both sensory and cholinergic fibers, we next asked whether blocking nicotinic transmission alone was sufficient to reproduce this phenotype by treating non-tumor-bearing mice with hex. Treatment with hex resulted in a significant reduction of NEB size compared to vehicle-treated animals (Figure 2h-i), phenocopying our findings within vagotomized animals. Collectively, these results establish cholinergic signaling as a regulator of NEB size and architecture in the healthy lung.

**Figure 2:**
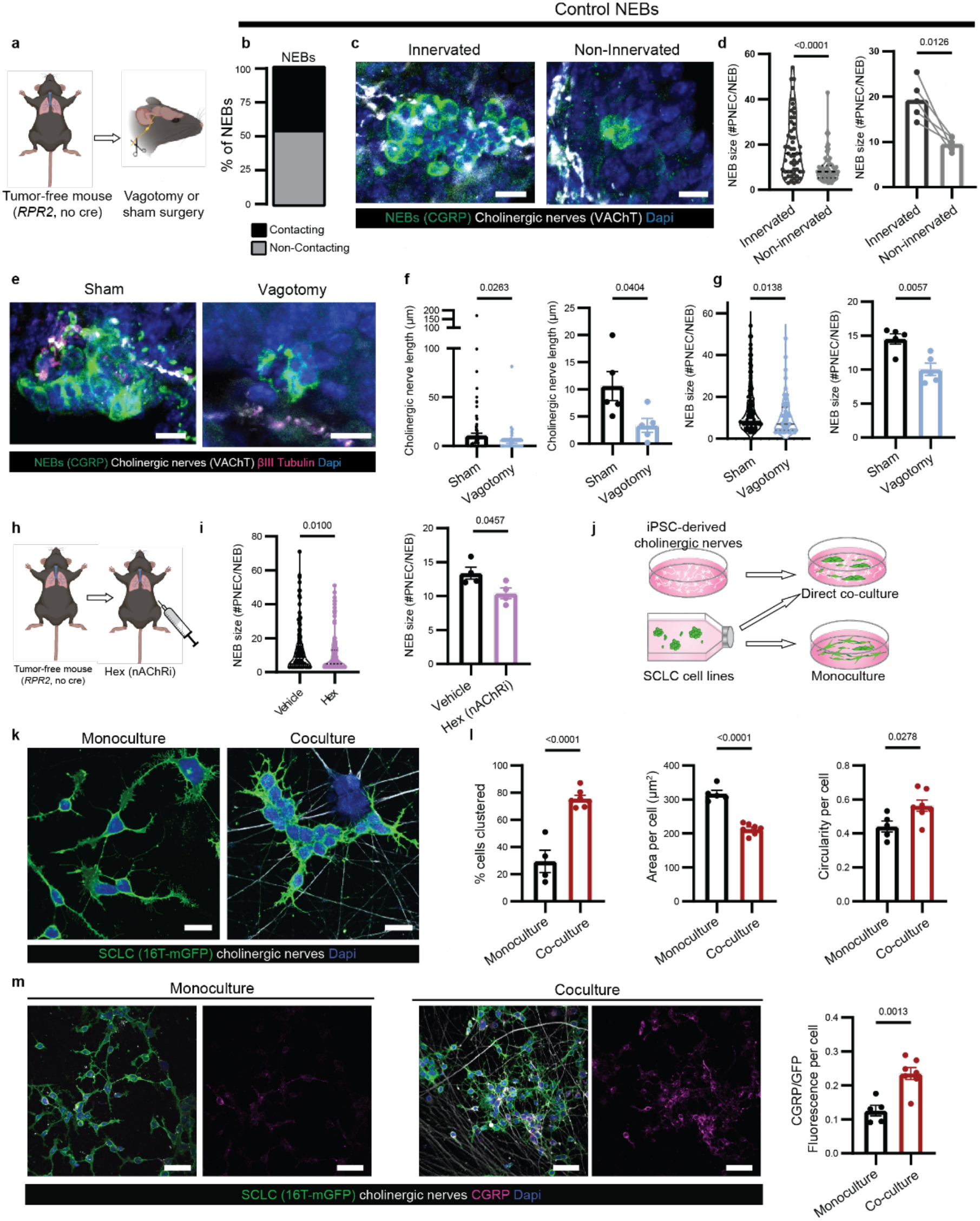
Cholinergic signaling dictates NEB and SCLC tumor cell architecture. **a)** Schematic of unilateral cervical vagotomy in non tumor-bearing *RPR2* mice. **b)** Percentage of NEBs contacting (black) vs not contacting (gray) cholinergic nerve fibers in sham-treated control animals (n=111 NEBs across 5 mice). **c)** Representative immunofluorescent images comparing NEBs (CGRP, green) which are innervated (left) or non-innervated (right) by cholinergic nerve fibers (VAChT, white) in sham-treated controls (scale bar = 10 μm). **d)** Quantification of NEB size (number of individual PNEC cells/ NEB) within sham-treated mice, based upon innervation status (left) (n=55 innervated NEBs, n=56 non-innervated NEBs) and averaged per animal (right; n=5 animals). **e)** Representative immunofluorescent images of NEBs (green) and nerves (βIII-tubulin, red; VAChT, white) taken from sham-treated controls and vagotomized animals (scale bar = 10 μm). **f)** NEB innervation comparing sham-treated and vagotomized animals, quantified by cumulative cholinergic nerve fiber length / NEB area, quantification per NEB (left; n=111 sham NEBs, n=63 vagotomy NEBs) and averaged per animal (right; n=5 animals /condition). **g)** Quantification of NEB size (number of individual PNEC cells/ NEB) of sham-treated compared to vagotomized animals, quantification per NEB (left; n=111 sham NEBs, n=63 vagotomy NEBs) and averaged per animal (right; n=5 animals/ condition). **h)** Schematic for nAChR inhibitor (hex) treatment in non-tumor bearing mice. **i)** Quantification of NEB size (number of individual PNEC cells/ NEB) comparing vehicle-treated and hex-treated animals, quantification per NEB (left; n=118 vehicle NEBs, n=124 hex NEBs) and averaged per animal (right; n=4 animals /condition). **j)** Schematic for direct co-culture of iPSC-derived cholinergic neurons with SCLC cells. Three independent replicate plates were cultured per condition. **k)** Representative immunofluorescent images of SCLC cells 16T-mGFP (green) in monoculture (left) or in co-culture with cholinergic neurons (βIII-tubulin, white; right; scale bar = 20 μm). **l)** Comparison of SCLC cellular morphology between monoculture and co-culture with cholinergic neurons, quantified by percentage of clustered (<15 μm between center of SCLC nuclei; left; n=4 monoculture, n=7 co-culture wells), average cell area (μm^2^; middle; n=5 monoculture wells, n=7 co-culture wells), and average cell circularity (right; n=5 monoculture wells, n=7 co-culture wells). **m)** Representative immunofluorescent images of CGRP protein expression (pink) in SCLC 16T-mGFP cells (green) either monocultured or co-cultured with cholinergic nerves (βIII-tubulin, white; scale bar = 50 μm), and comparison of CGRP protein levels quantified as CGRP fluorescence normalized to GFP fluorescence per cell, averaged per well (n=5 monoculture wells, n=7 co-culture wells). Analysis with Mann-Whitney-U test used in **d** (left), **f** (left), **g** (left), **i**, paired t-test in **d** (right), and unpaired t-test in **f** (right), **g** (right), **l**, **m**.

Given the role of cholinergic nerves in NEB homeostasis, we asked whether these neuroendocrine-cholinergic interactions are maintained in tumor cells and likewise influence tumor cell architecture using a co-culture of iPSC-derived cholinergic neurons with the murine 16T SCLC cell line^19^ (Figure 2j). Neurons were validated both histologically and were confirmed to be spontaneously active (Figure S4a-b). Immunofluorescence analysis of SCLC cells in co-culture demonstrated that cholinergic nerves promoted a morphology shift towards a neuroendocrine phenotype, whereby SCLC cells became smaller, rounder, and clustered closely together (Figure 2k-l) - mirroring normal PNEC morphology and clustering within the lung. 16T cells also demonstrated a clear increase in CGRP expression, an established marker of neuroendocrine state, upon co-culture with cholinergic neurons (Figure 2m). This increased CGRP expression and morphology change in response to co-culture was also observed in additional cell lines, murine 1014 SCLC and human H446 SCLC (Figure S5a-h, S6a-b). Cholinergic input therefore not only maintains NEB architecture in the normal lung but also drives SCLC cells toward a neuroendocrine phenotype, linking this neural axis to the NE state that defines the disease.

### Cholinergic nerves govern the neuroendocrine state in SCLC

SCLC is highly plastic and can be divided into subtypes according to neuroendocrine (NE) features, including transcriptional profiling and morphology^5,7,31^. Given cholinergic-driven neuroendocrine identity seen *in vitro*, we next used SCLC cell miner (https://discover.nci.nih.gov/SclcCellMinerCDB/) to investigate how AChR expression varies between NE-positive scoring and NE-negative scoring SCLC cell types. AChR expression was significantly higher in NE-positive lines (Figure 3a-b). By contrast, adrenergic receptor expression showed no relationship with NE status (Figure S7a-b), indicating that the cholinergic receptor enrichment does not reflect a broad upregulation of neurotransmitter receptors, but a specific association with neuroendocrine identity in SCLC.

**Figure 3:**
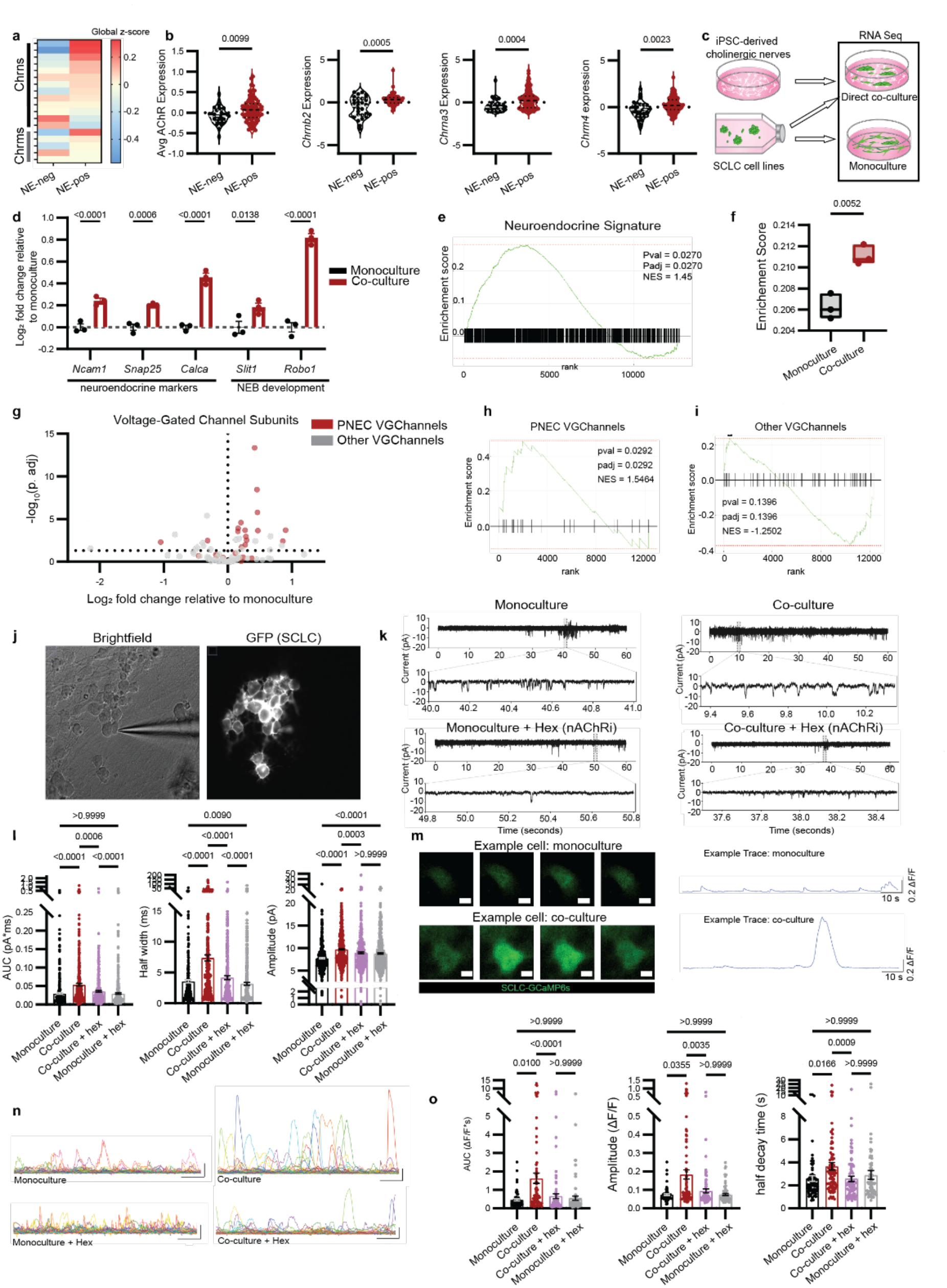
Cholinergic nerves induce a neuroendocrine phenotype in SCLC cells. **a)** Heat map depicting AChR RNA expression comparing NE-negative vs. NE-positive SCLC cell lines, quantified by mean global z-score (n=30 NE-negative cell lines, n=86 NE-positive cell lines). **b)** Comparison of RNA expression (global z-score) comparing NE-negative and NE-positive cell lines of: all AChR expression averaged (left), and individual genes *Chrnb2*, *Chrna3*, and *Chrm4* (right; n=30 NE-negative cell lines, 86 NE-positive cell lines). **c)** Schematic of SCLC-neuron co-culture used for bulk RNA sequencing. **d)** Comparison of neuroendocrine marker gene expression and NEB developmental gene expression in SCLC cells either in monoculture and in co-culture with cholinergic neurons; quantified as log_2_ fold change relative to monoculture (n=3 biological replicates per condition). **e)** Pathway enrichment of neuroendocrine signature, using genes ranked by log_2_ fold change in co-culture relative to monoculture (positive NES indicates enrichment in co-culture with neurons). **f)** Enrichment score of neuroendocrine signature comparing gene expression of SCLC cells either in monoculture or in co-culture with neurons; quantified by singscore enrichment score (n=3 replicates per condition). **g)** Volcano plot of differentially expressed voltage-gated channel complex subunit genes, with PNEC-associated genes in red and non-PNEC associated in gray (x-axis: log_⁡2_ fold change of gene expression in co-cultured vs. monocultured SCLC cells, y-axis: −log_⁡10_(p. adj)); positive log_⁡2_ fold change indicates upregulation in co-culture. **h)** Pathway enrichment of PNEC-associated voltage-gated channel genes, using genes ranked by log_⁡2_ fold change in co-culture relative to monoculture (positive NES indicates enrichment in co-culture with neurons). **i)** As in **h**, except plotting other, non-PNEC-associated voltage-gated channel genes. **j)** Representative images of whole cell patch clamp electrophysiology in 16T-mGFP cells, shown in brightfield (left) and GFP fluorescence (right). **k)** Representative recordings of spontaneous membrane currents in 16T-mGFP cells in monoculture (upper left), monoculture + nAChRi hex (lower left), co-culture with cholinergic neurons (upper right), co-culture + nAChRi hex (lower right). **l)** Comparison of 16T-mGFP current properties across monoculture (black), co-culture (red), co-culture + hex (purple), and monoculture + hex (gray); quantified as area under the curve, AUC (pA*ms; left), half-width (ms; middle), and amplitude (pA; right; n=453 events from 15 cells in monoculture, n=1143 events from 30 cells in co-culture with neurons, n=844 events from 25 cells in co-culture + hex, n=656 events from 19 cells in monoculture + hex) **m)** Representative images (scale bar = 10 μm) and traces (scale bars = 0.2 ΔF/F (y), 10 s (x)). of single 16T-GCaMP6s cell calcium transients in monoculture or co-culture. **n)** Representative calcium transient traces of all 16T-GCaMP6s cells analyzed; each color corresponds to a different cell. Scale bars = 0.2 ΔF/F (y-axis), 20 seconds (x-axis). **o)** Comparison of 16T-GCaMP6s calcium transient properties between monoculture (black), co-culture with neurons (red), co-culture + hex (purple), and monoculture + hex (gray), quantified as area under the curve (ΔF/F*s; left), transient amplitude (ΔF/F; middle) and half decay time (s; right; n=66 cells in monoculture, n=92 cells in co-culture with neurons, n=93 cells in co-culture + hex, n=81 cells in monoculture + hex; 3 well replicates per condition). Analysis with Mann-Whitney-U test used in **b,** multiple unpaired t-tests with 0.01 false discovery rate used in **d**, unpaired t-test used in **f**, Kruskal-Wallis test with Dunn’s multiple comparisons used in **l** and **o** (left, middle), and ordinary one-way ANOVA with multiple comparisons used in **o** (right).

To ask whether cholinergic input is sufficient to drive a neuroendocrine transcriptional state, we performed bulk RNA sequencing of 16T cells in monoculture or in co-culture with cholinergic neurons (Figure 3c). Transcriptomic analysis revealed widespread gene expression changes between these two conditions (Figure S8a-b), including the upregulation of key neuroendocrine genes *Calca* (CGRP), *Ncam1*, and *Snap25*, as well as *Robo1* and *Slit1*, which mediate the clustering of normal PNECs into NEBs^44^ (Figure 3d) in co-cultured cells. To test whether these changes amount to a coordinated shift rather than isolated gene-level effects, we derived a normal PNEC identity signature from the single-cell dataset used above (GSE252735)^11^, comparing PNEC marker genes against other pulmonary cell types. Gene set enrichment analysis (GSEA) showed significant enrichment of this signature in co-cultured versus monocultured 16T cells (Figure 3e-f), supporting a global shift toward a neuroendocrine cell state in the presence of cholinergic neurons.

Unbiased GSEA of the Molecular Signatures Database (MSigDB) Hallmark collection further revealed upregulation of mTORC1 signaling and Myc targets in co-culture (Figure S8c) - key oncogenic pathways implicated both in SCLC pathogenesis and, more recently, in the regulation of neuroendocrine identity in SCLC and other tumors^45–51^, suggesting that cholinergic input converges on programs already known to control the NE state. Finally, this phenotype was specific to cholinergic input, as neither the morphological nor the transcriptomic changes were recapitulated upon co-culture with iPSC-derived glutamatergic neurons (Figure S9a-g). These findings point to a neuronal subtype–specific phenotypic plasticity of SCLC and underscore the need to disentangle how distinct contributions of neuronal subpopulations and tissue contexts shape neural–tumor interactions.

### Activity-induced changes to electrical properties of SCLC

Electrical excitability is a hallmark feature of PNECs^52–54^, and has recently been shown to be an important aspect of cell-intrinsic pathophysiology in NE-positive, but not NE-negative, SCLC^7^. To investigate whether cholinergic input alters the electrophysiological properties of SCLC, we first analyzed unbiased AmiGO signatures of voltage-gated sodium, potassium, and calcium channel complexes (VGSC, 0001518; VGCC, 0005891; VGKC, 0008076) within our bulk RNA sequencing dataset. Co-culture with cholinergic neurons induced a marked shift in ion channel composition rather than a global increase in channel expression (Figure S10a), raising the possibility of a coordinated switch toward an NE-like channel repertoire. To test this, we cross-referenced this unbiased list of channels with the NE signature, which produced a list of “PNEC-associated” voltage-gated channels (VGChannels) that are collectively and specifically highly expressed in PNEC cells (Figure S10b). These PNEC-associated VGChannels were significantly enriched in SCLC cells co-cultured with cholinergic neurons relative to monocultured cells, whereas other/non-PNEC associated VGChannels did not demonstrate enrichment (Figure 3g-i), indicating a selective reprogramming of channel composition toward a PNEC-like profile rather than a generalized increase in excitability-related transcripts. These findings raised the question of whether this transcriptional plasticity of ion channels extends to the functional electrical properties of SCLC.

Recent studies have demonstrated that NE-positive SCLC cells are electrically responsive to acetylcholine (ACh) agonists^7^. Given that ACh is the primary neurotransmitter released by cholinergic nerves, we assessed the electrical properties of SCLC cells either alone or in co-culture with cholinergic neurons. Whole-cell voltage clamp recordings from SCLC cells revealed spontaneous currents in both mono- and co-cultured cells (Figure 3j-k). Although no change in frequency across conditions was observed (Figure S11), SCLC cells in co-culture with neurons demonstrated a significant increase in peak magnitude (area under the curve, AUC), half-width, and amplitude (Figure 3l) of spontaneous currents. Nicotinic AChRs (nAChRs) are ligand-gated ion channels that mediate rapid ACh-evoked sodium and calcium influx, in contrast to the metabotropic muscarinic receptors^55^. Accordingly, inhibition of these nicotinic receptors, via the addition of hex, significantly abrogated the neuronally-driven increase in current magnitude within the SCLC cells (Figure 3l).

Calcium signaling is a critical aspect of neuroendocrine cell biology, coupling membrane depolarization to hormone production and release^52,56,57^, and is frequently co-opted by tumor cells to drive oncogenic gene expression and signaling^58–62^. We therefore engineered 16T cells to express the genetically encoded calcium indicator GCaMP6s, enabling live-cell imaging of calcium transients. When compared to monocultured cells, 16T-GCaMP6s cells in co-culture with cholinergic neurons demonstrated increased magnitude, amplitude, and decay time of calcium transients (Figure 3m-o), which were blocked by the addition of hex (Figure 3o), mirroring the electrophysiological findings. Collectively, these results demonstrate that cholinergic input reprograms ion channel composition in SCLC cells toward a PNEC-like profile resulting in heightened spontaneous electrical and calcium activity, in a manner dependent on nicotinic signaling.

### Vagal innervation maintains neuroendocrine state of established tumors

Having established that cholinergic input induces a neuroendocrine state *in vitro*, we next asked whether vagal cholinergic signaling is also required to maintain this state in established SCLC tumors *in vivo*. We performed unilateral cervical vagotomy or sham surgery in SCLC-bearing mice three months after tumor induction (Figure 4a), a timepoint early in disease progression but after initiation has occurred. As previously established^13^, vagotomy performed after tumor formation had no significant impact on tumor burden (Figure S12a), allowing protein expression to be assessed within existing tumors independently of changes in tumor size. Two months following vagotomy, SCLC tumors showed significant reduction of key neuroendocrine marker proteins CGRP and NCAM1 relative to tumors from sham-manipulated controls (Figure 4b-c). Denervation therefore drives established SCLC tumors away from a neuroendocrine phenotype, indicating that ongoing vagal input is required not only for tumor initiation but for continued maintenance of the neuroendocrine state.

**Figure 4:**
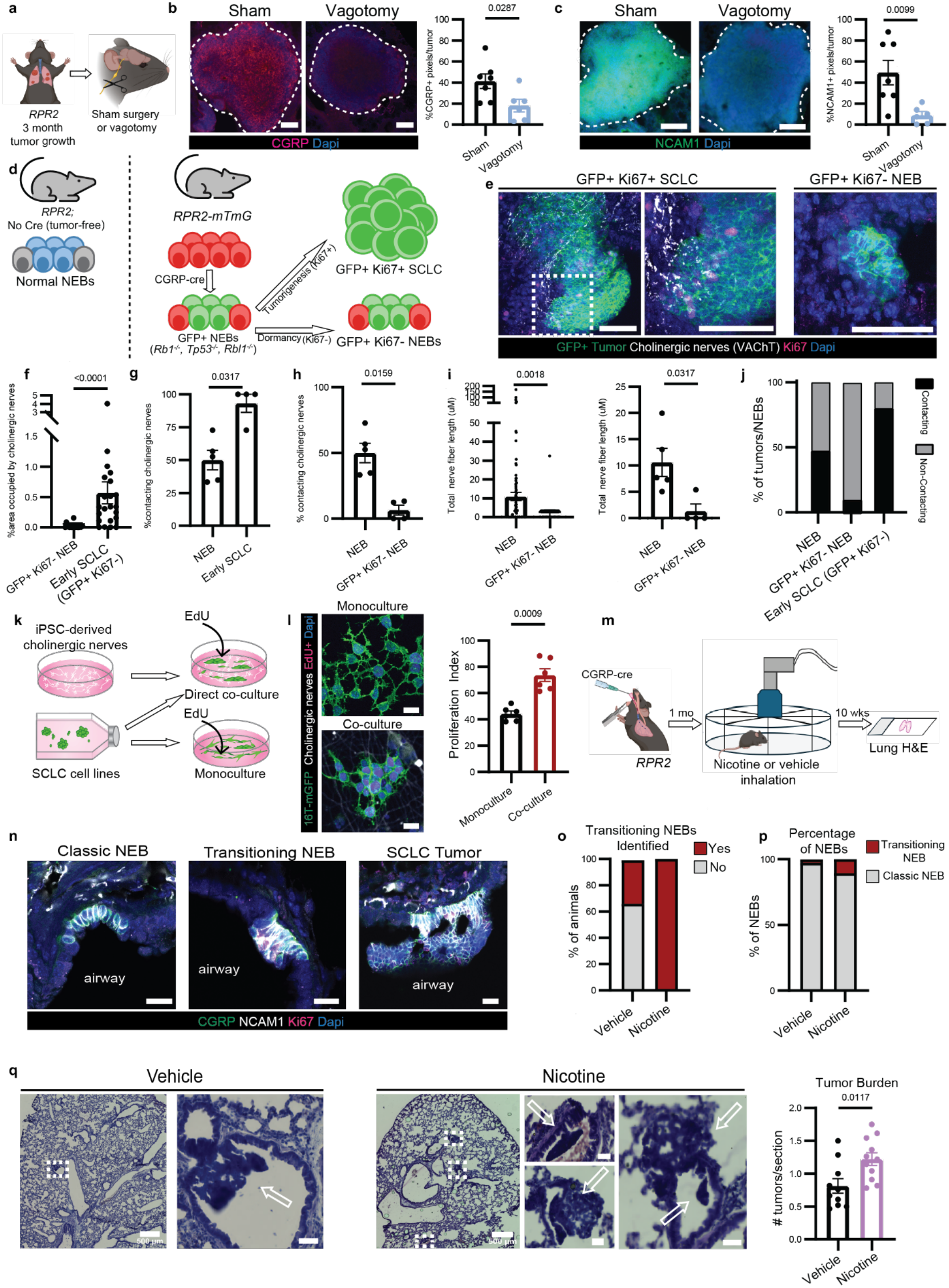
Nicotinic signaling drives SCLC transformation. **a)** Experimental paradigm of vagotomy or sham surgery in tumor-bearing *RPR2* mice (surgeries performed 3 months after tumor induction). **b)** Representative immunofluorescent images and quantification of CGRP protein expression (pink) comparing sham-treated or vagotomized animals (scale bar = 200 μm), tumor outlined with dashed white line; CGRP expression quantified by percentage of CGRP-positive pixels per tumor, averaged per mouse (n=257 tumors analyzed from 7 sham-treated animals, n=159 tumors analyzed from 6 vagotomized animals). **c)** As in **b**, with analysis shown for NCAM1 (green; n=211 tumors analyzed from 7 sham-treated animals, n=137 tumors analyzed from 6 vagotomized animals). **d)** Schematic of experimental design comparing either normal NEBs in tumor-free mice (left) against not yet transformed GFP+ Ki67- NEBs or early GFP+ Ki67+ SCLC tumors within *RPR2*-*mTmG* mice. **e)** Representative immunofluorescent images demonstrating cholinergic innervation of GFP+ Ki67+ SCLC tumor with zoomed-in region to the right (scale bars = 50 μm) and GFP+ Ki67- NEB (scale bar = 50 μm). **f)** Percentage of area occupied by cholinergic nerve fibers, comparing untransformed GFP+ Ki67- NEBs and GFP+ Ki67+ *in situ* tumors. **g)** Quantification of percent normal NEBs and early SCLC (GFP+ Ki67+) contacting cholinergic nerve fibers (n=111 NEBs analyzed from 5 mice, n=26 early/*in situ* SCLC tumors analyzed from 4 mice). **h)** Quantification of percent normal NEBs and GFP+ Ki67- NEBs contacting cholinergic nerve fibers (n=111 NEBs analyzed from 5 mice, n=15 GFP+ Ki67- NEBs analyzed from 4 mice). **i)** Comparison of NEB innervation across normal NEBs and GFP+ Ki67- NEBs, quantified by cumulative cholinergic nerve fiber length (μm); data shown per NEB (left) and averaged per animal (right; n=111 NEBs analyzed from 5 mice for normal NEBs, n=15 NEBs analyzed from 4 mice for GFP+ Ki67- NEBs). **j)** Comparison of percentage normal NEBs, GFP+ Ki67- NEBs, and GFP+ Ki67+ early SCLC tumors contacting cholinergic nerve fibers (n=111 NEBs analyzed from 5 mice for normal NEBs, n=15 NEBs analyzed from 4 mice for GFP+ Ki67- NEBs, n=26 early/*in situ* SCLC tumors analyzed from 4 mice). **k)** Schematic of EdU proliferation assay in cholinergic neuron-SCLC co-culture system. **l)** Representative immunofluorescent images and quantification of 16T-mGFP (green) proliferation index (EdU+, pink) comparing SCLC cells in monoculture and in co-culture with cholinergic nerves (white; scale bar = 20 μm; n=6 wells per condition). **m)** Experimental paradigm for treatment of *RPR2* mice with either nicotine or vehicle control. **n)** Representative immunofluorescent images of NEB, transitioning NEB, and SCLC tumor; CGRP (green), NCAM1 (white), Ki67 (pink). **o)** Quantification of percent animals in which transitioning NEBs were identified, comparing vehicle-treated and nicotine-treated animals (n=3 vehicle-treated, n=4 nicotine-treated animals). **p)** Quantification of percent of all NEBs which were identified to be in a transitioning state, comparing vehicle-treated and nicotine-treated animals (n=1/38 NEBs analyzed from 3 vehicle-treated animals, n=8/76 NEBs analyzed from 4 nicotine-treated animals). **q)** Representative histological images of lung sections (scale bar = 500 μm) and zoomed-in tumor regions (scale bar = 50 μm) in *RPR2* mice, white arrows indicate tumors (right); quantification of tumor burden of lungs from vehicle-treated and nicotine-treated animals (right; n=10 vehicle-treated, n=11 nicotine-treated animals). Analysis with unpaired t-test used in **b**, **c**, **g**, **h**, **i** (right), **l**, and **q**, and Mann-Whitney-U test used in **f** and **i** (left).

### Neuronal microenvironment marks neuroendocrine lesions poised for malignant transformation

Neuroendocrine identity has been linked to both SCLC initiation and aggressiveness^5–8,63^. As we found that cholinergic nerves maintain this state and are critical for both normal and malignant NEB/SCLC dynamics, we hypothesized that cholinergic innervation would mark NEBs as preferentially susceptible to transformation, and asked whether innervated NEBs give rise to tumors more readily than non-innervated ones. We thus induced tumors in our *RPR2*-*mTmG* strain using intratracheal administration of adeno-CGRP-cre virus, restricting tumor suppressor deletion and GFP labeling to cells expressing CGRP, a PNEC-specific promoter (Figure 4d).This labels the entire initiated PNEC population, allowing lesions that have transformed and those that have not to be compared within the same animal. Histological analysis was performed to evaluate patterns of cholinergic innervation within early-stage SCLC tumors and the untransformed NEBs, defined as a collection of 3 or more GFP+ cells which did not demonstrate any Ki67 positivity^64^ (Figure 4e). This revealed a significantly higher proportion of innervated early SCLC tumors as compared to untransformed NEBs (Figure 4f). We then compared these patterns to previously analyzed healthy NEBs in non-tumor bearing mice (Figure 2b) and found that there was a significantly increased proportion of early SCLCs that were innervated by cholinergic fibers (Figure 4g). Conversely, there was a significant decrease in the proportion of NEBs that were in contact with cholinergic fibers yet had not undergone transformation (GFP+ Ki67-) (Figure 4h), suggesting that innervated NEBs preferentially progressed into tumors, leaving predominantly non-innervated lesions behind. Concordantly, we observed a significant decrease in total cholinergic nerve fiber length within the GFP+ Ki67- NEB microenvironment when compared to healthy NEBs (Figure 4i-j) - collectively correlating the presence of cholinergic nerves with NEB proliferation and tumor formation.

To test whether cholinergic nerves indeed drive proliferation of neuroendocrine cells, cholinergic neurons were co-cultured with 16T SCLC cells and found to significantly increase their proliferation index (Figure 4k-l). Co-cultured 16T cells also showed elevated phospho-S6 levels, a readout of mTORC1 activity (Figure S8d), confirming at the protein level the mTORC1 enrichment identified transcriptomically (Figure S8c) and linking cholinergic input to a pathway implicated in both SCLC growth and neuroendocrine tumorigenesis^45,65–67^. Together, these findings place cholinergic nerves at the NEB-to-SCLC transformation niche and show that cholinergic neurons promote NEB and SCLC proliferation.

### Exposure to nicotine accelerates SCLC initiation

Nicotine is a direct agonist of nicotinic AChRs and, unlike the nitrosamines and polycyclic aromatic hydrocarbons in tobacco smoke, is not itself mutagenic^68^ — making it a means of activating cholinergic signaling without introducing genotoxic stress. Given the association between nicotine exposure and SCLC^68–71^, we asked whether direct nicotine exposure was sufficient to induce the shift toward the NE phenotype in 16T SCLC cells. Concordant with co-culture experiments, nicotine spike-in elicited a calcium response within the 16T-GCaMP6s cells, not observed in control cells exposed to vehicle (Figure S13a-e). Furthermore, 16T cells demonstrated an increase in CGRP protein expression following a 48 hour nicotine exposure (Figure S13f-g).

Importantly, the magnitude of increased CGRP protein levels was less than was observed in co-culture (Figure S13h), suggesting that nicotine may be sufficient to induce increased CGRP levels, but alone may be distinct from other mechanisms involved in co-culture such as sustained ACh exposure or other paracrine factors. Taken together, these results suggest that nAChR activation in SCLC contributes to both calcium transients and increased CGRP expression observed in co-culture.

We thus evaluated whether direct nicotine exposure accelerates SCLC initiation. Starting one month after tumor induction, *RPR2* animals were treated with either aerosolized nicotine or vehicle for 10 weeks, a timepoint selected to capture effects on initiation rather than on established disease (Figure 4m). At the endpoint, both NEBs and tumors were histologically assessed across whole lungs. Using CGRP and NCAM1 as dual markers, we identified three structures: normal untransformed NEBs (non-proliferating/Ki67-, classic morphology), NEBs transitioning into tumors (“transitioning NEBs”) (proliferating/Ki67+ and/or abnormal morphology), and fully-formed tumors (proliferating/Ki67+ and substantial growth into the airway or lung parenchyma) (Figure 4n). Importantly, transitioning NEBs were identified in 100% of nicotine-treated mice, while only detected in ∼30% of vehicle-treated mice (Figure 4o). Further, these transitioning NEBs made up ∼10% of all NEBs within the nicotine-treated condition, while they accounted for only ∼2% of all NEBs in vehicle-treated conditions (Figure 4p). Lastly, nicotine-treated mice demonstrated a significantly greater tumor burden than vehicle-treated controls (Figure 4q). These results suggest that nicotine exposure is sufficient to accelerate SCLC tumor initiation.

## Discussion

The influence of cholinergic signaling on SCLC demonstrated here adds to the growing evidence highlighting the importance of neurobiology in cancer. These findings indicate that cholinergic nerves regulate the neuroendocrine state of SCLC, acting through nicotinic receptors to drive electrical, morphological, and transcriptional features of neuroendocrine identity, and that loss of this input causes established tumors to shift away from that state. This regulation appears to be conserved from normal lung biology, as the same signaling axis maintained the architecture of healthy neuroepithelial bodies and induced expression of the genes that drive their formation from solitary pulmonary neuroendocrine cells^44^. How cholinergic nerves communicate with normal PNECs remains largely unknown, and resolving this may clarify which mechanisms SCLC co-opts during transformation.

Much of cancer neuroscience has characterized neural influence of malignant disease progression in terms of growth, invasion, and metastasis; these results instead identify nerves as regulators of tumor cell state. This distinction is consequential in SCLC, where neuroendocrine identity is itself tied to initiation and aggressiveness^5,6,8,63^, and where plasticity between neuroendocrine and non-neuroendocrine states shapes disease behavior. That different neuronal populations produce different outcomes, and that cholinergic signaling has been reported to promote some malignancies and suppress others^72^, indicates that neural regulation of cancer will need to be resolved at the level of specific neuronal subtypes and receptor classes rather than innervation as a whole.

Cholinergic dependence was also stage restricted. Cholinergic fibers were abundant at early lesions and largely absent from advanced tumors, which suggests that neural dependencies may be dynamic features of tumor development, detectable only within the window in which they operate. Understanding how these dependencies change across initiation, progression, and metastasis will be necessary to determine when neural interventions could be effective and argues for studying nerve–tumor interactions at various stages of disease progression rather than at endpoint. The question extends to transitions between tumor identities. mTORC1 signaling, which cholinergic input activated in our co-culture model, has been identified as a driver of the phenotypic switch from lung adenocarcinoma to SCLC^45^. Whether cholinergic signaling contributes to this transition is an important open question, as it would implicate neural input not only in the initiation of SCLC from neuroendocrine cells but in the acquisition of neuroendocrine identity by tumors of distinct origin.

Our finding that nicotine accelerates SCLC initiation warrants further investigation. Smoking is the dominant risk factor for SCLC, and this relationship has been attributed principally to the genotoxic constituents of tobacco smoke^68–71^. Nicotine itself is not among them. That a non-mutagenic nicotinic agonist expedited transformation indicates that receptor signaling, independent of additional DNA damage, can influence whether, and when, genetically primed cells become malignant. Because our model carries pre-existing loss of key tumor suppressors, these results do not identify nicotine as an initiator of SCLC, but do suggest that nicotine exposure may accelerate a process set in motion by genetic events.

Finally, the neuroendocrine state in SCLC is associated with aggressive growth, treatment resistance, and differential therapeutic response^73–76^, and SCLC remains a disease with limited treatment options and poor prognosis. The plasticity that makes this cancer difficult to treat also makes it manipulable. If cholinergic signaling can move tumors between states, it may be possible to direct cells toward whichever state is most vulnerable to available therapy — suppressing neuroendocrine identity where it confers resistance, or restoring it where neuroendocrine features are required for targeted agents to act. Evaluating the effects of cholinergic signaling on other components of the lung tumor microenvironment, including immune, vascular, and stromal populations, may reveal additional indirect contributions to pathogenesis. In a tumor type which is notoriously difficult to treat and quick to develop treatment resistance, these findings open up the possibility that we may be able to use cholinergic modulation to fine-tune tumor cell state and synergize with existing therapeutics.

## Supplemental Figures

**Supplemental Figure 1:**
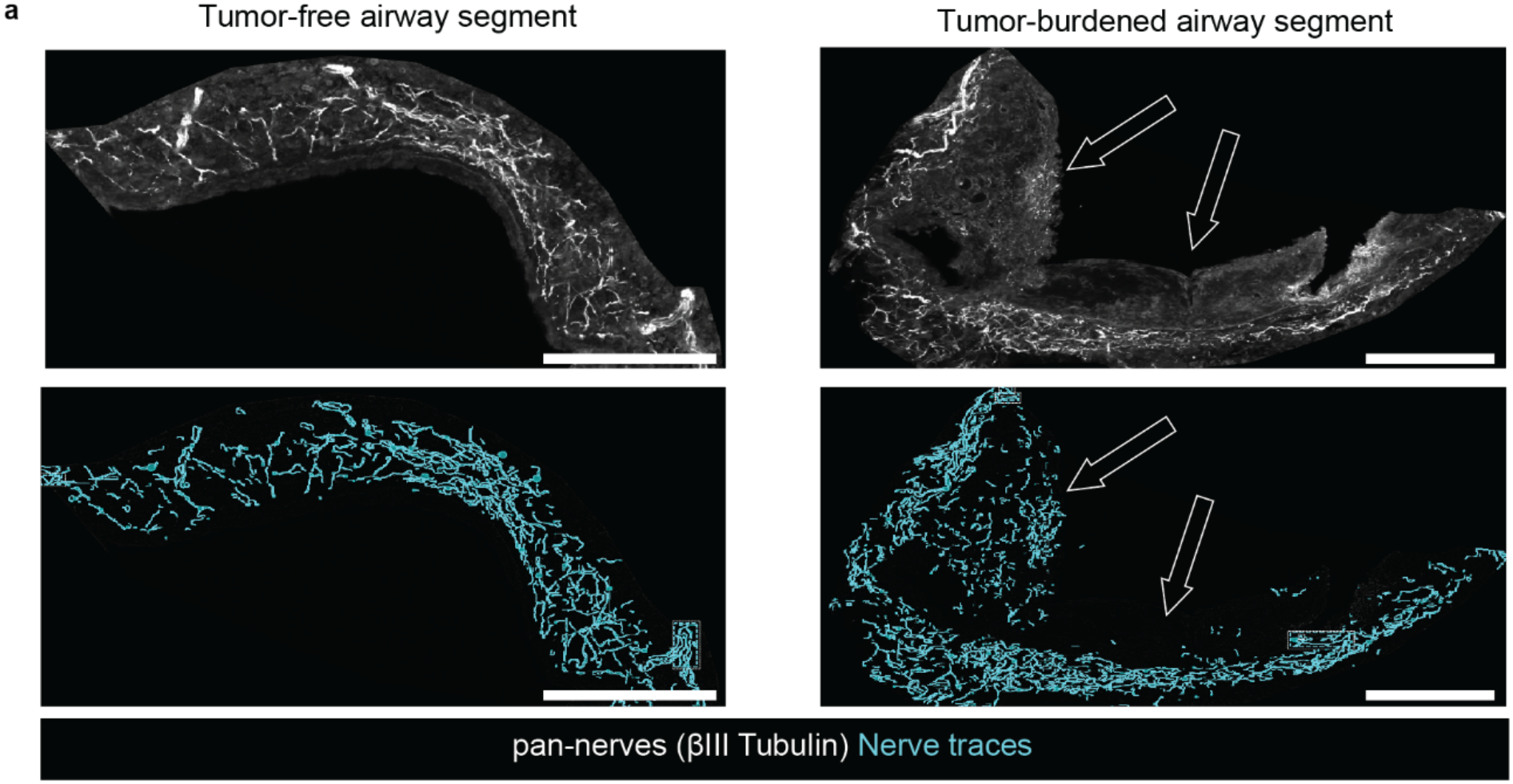
Neuronal tracing in SCLC tumors. **a)** Representative images of tumor-free airway region (left) and matched tumor-burdened (right) airway segment from the same airway within the same mouse; stained for peripheral nerves (βIII-tubulin, white) and neurite traces (cyan) (scale bar = 1mm). Arrows indicate tumor growth on airway.

**Supplemental Figure 2:**
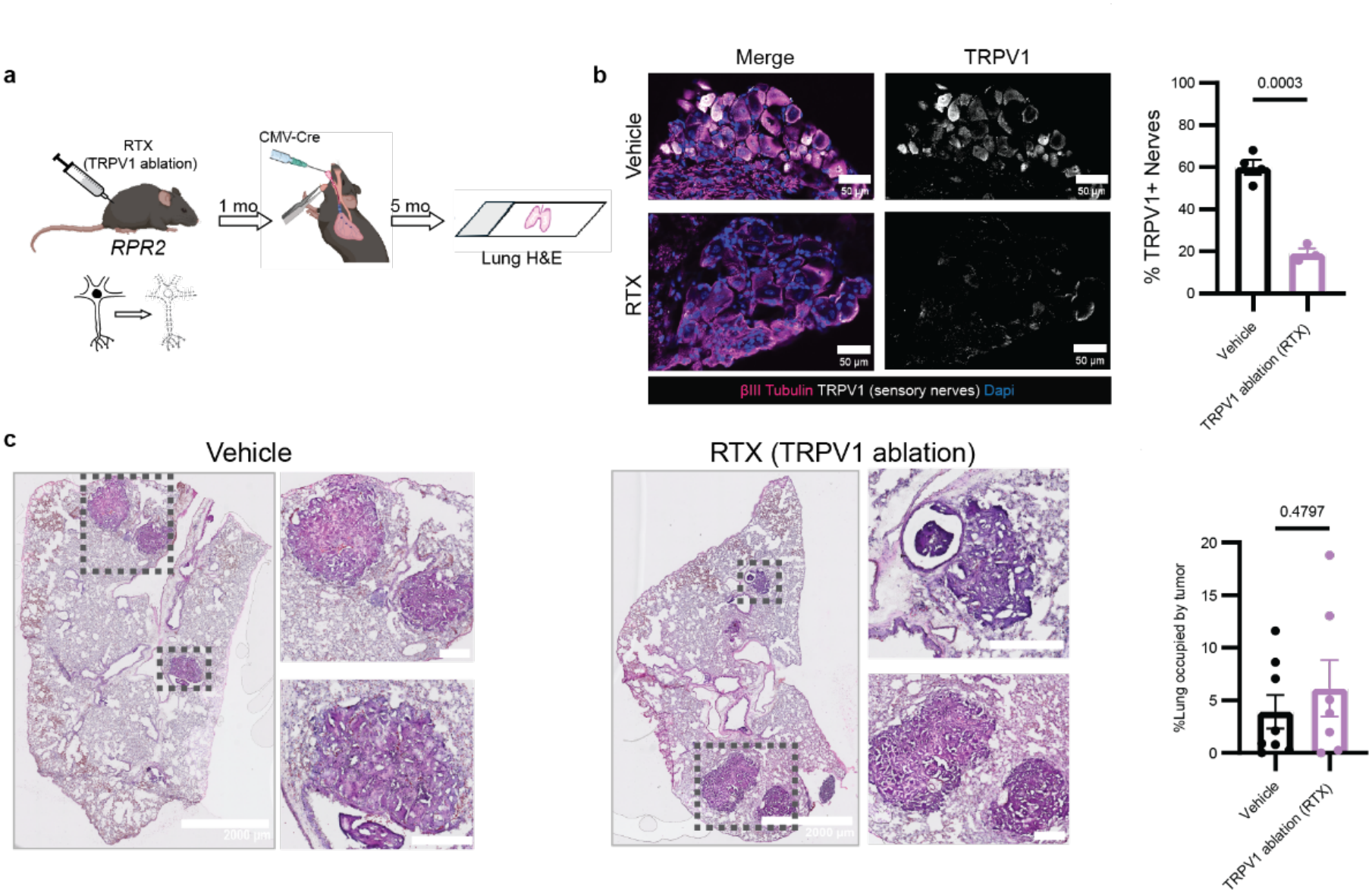
TRPV1 ablation via RTX has no effect on SCLC tumor burden. **a)** Experimental schema depicting TRPV1 nerve ablation in *RPR2* mice using resiniferatoxin (RTX). **b)** Representative images of dorsal root ganglia (DRG) stained for pan-nerves (βIII-tubulin, pink) and sensory nerves (TRPV1, white) within vehicle and RTX-treated mice (right; scale bar = 50 μm); comparison of TRPV1+ neural cell bodies between vehicle-treated and RTX-treated animals, quantified by percentage of TRPV1+ cell bodies within DRG averaged per animal (right; n=4 vehicle-treated mice, n=3 RTX-treated mice). **c)** Representative images and quantification of tumor burden (quantified by percentage of lung occupied by tumor) between vehicle-treated and RTX-treated mice (n=8 vehicle-treated, n=7 RTX-treated animals); (whole lung scale bar = 2000 μm, zoomed-in tumor scale bar = 300 μm) Unpaired t-test used in **b** and **c**.

**Supplemental Figure 3:**
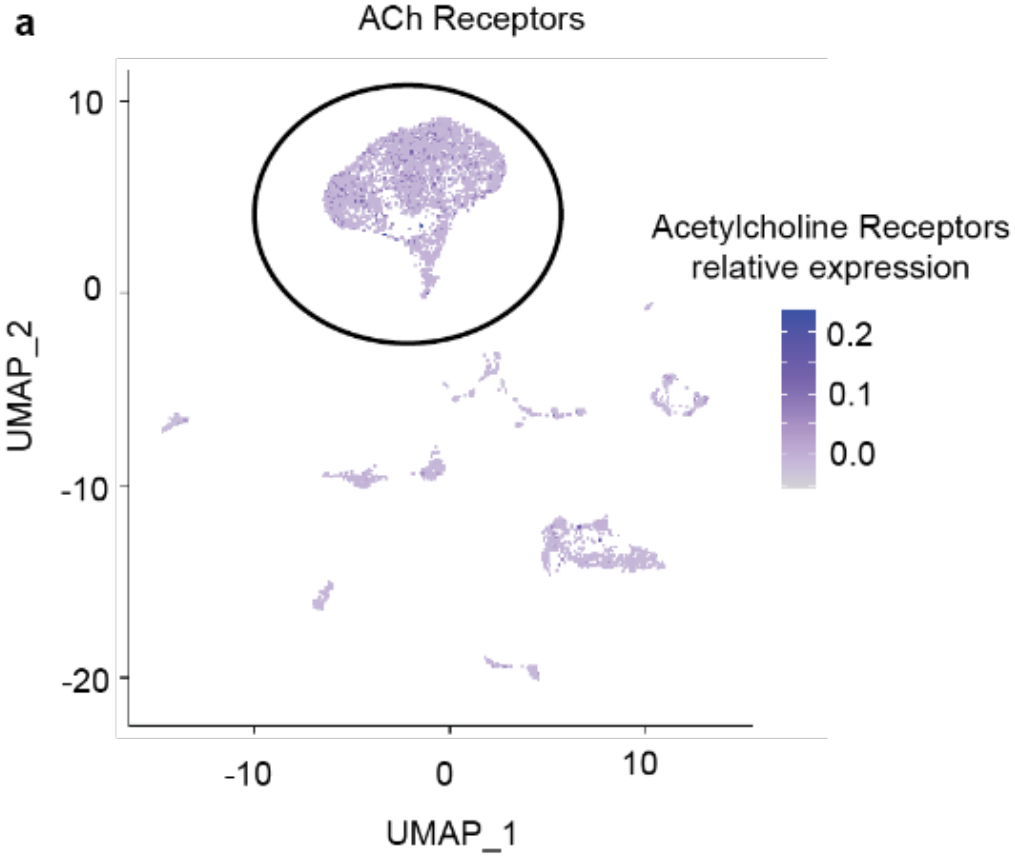
AChR expression in pulmonary neuroendocrine cells. **a)** UMAP of single-cell RNA sequencing data of murine lung, analyzed from GSE252735, showing relative expression of AChR gene module. The neuroendocrine cell cluster is circled in black.

**Supplemental Figure 4:**
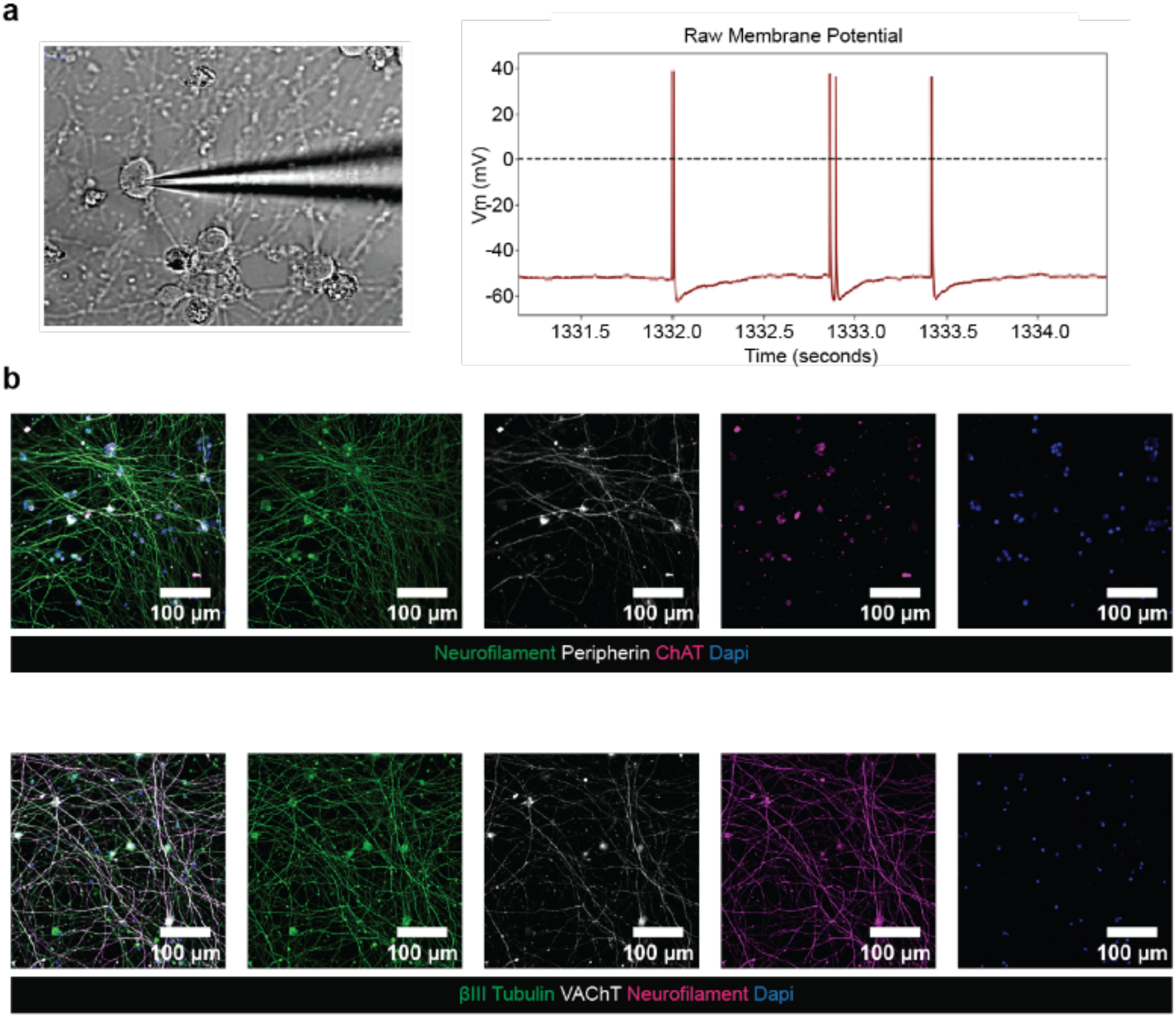
Validation of cholinergic neurons. **a)** Representative image and raw membrane potential from whole-cell patched iPSC derived cholinergic neurons. **b)** Representative images demonstrating staining of iPSC-derived cholinergic neurons; Top row: neurofilament (green), Peripherin (white), Choline acetyltransferase (ChAT, pink); Bottom row: Tuj1 (βIII-tubulin, green), Vesicular acetylcholine transferase (VAChT, white)), and Neurofilament (pink) (scale bars = 100μm).

**Supplemental Figure 5:**
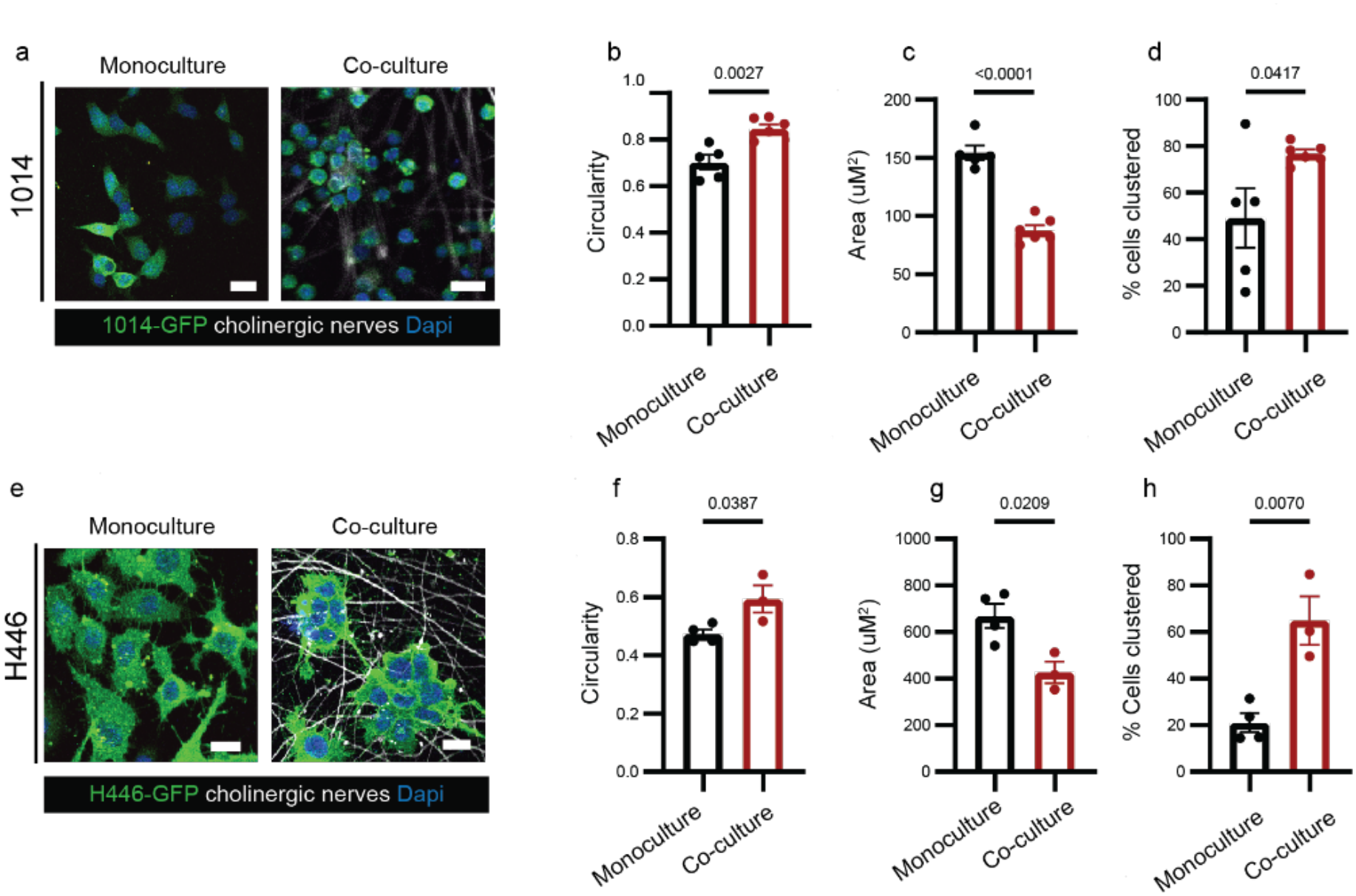
Cholinergic nerves drive morphological changes in additional cell lines. **a)** Representative images of murine SCLC 1014 cell line either in monoculture or in co-culture with cholinergic neurons (GFP, green; βIII-tubulin, white; scale bars = 20 μm). **b-d)** Quantification of 1014 cell morphology compared between monoculture and co-culture with cholinergic neurons: **b)** circularity, **c)** cell area, **d)** percentage of cells clustered (<15 μm between the center of two 1014 cell nuclei) (n=5 monoculture wells, n=6 co-culture wells). **e)** Representative images of human SCLC H446 cell line either in monoculture or in co-culture with cholinergic neurons (GFP, green; βIII-tubulin, white; scale bars = 20 μm). **f-h)** Quantification of H446 cell morphology between monoculture and co-culture: **f)** circularity, **g)** cell area, **h)** percentage of cells clustered (<15 μm between the center of two 1014 cell nuclei; n=4 monoculture wells, n=3 co-culture wells). Unpaired t-test used in all graphs.

**Supplemental Figure 6:**
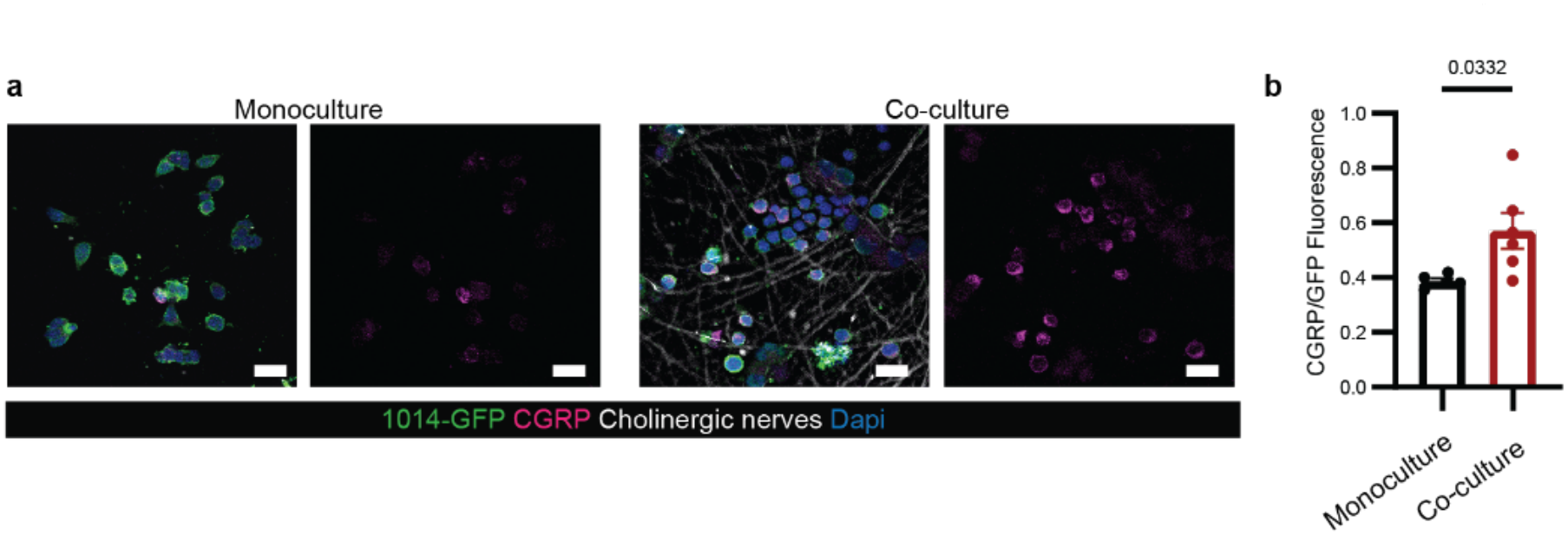
Validation of cholinergic neuron-induced CGRP expression in additional cell line. **a)** Representative images of CGRP fluorescence (pink) in SCLC murine cell line 1014-GFP comparing between monoculture (left) or co-culture with cholinergic neurons (right; GFP, green; CGRP, pink; βIII-tubulin, white; scale bars = 20 μm). **b)** Quantification of CGRP protein, measured by CGRP fluorescence normalized to GFP fluorescence per cell (n=5 monoculture wells, n=6 co-culture wells). Unpaired t-test used in b.

**Supplemental Figure 7:**
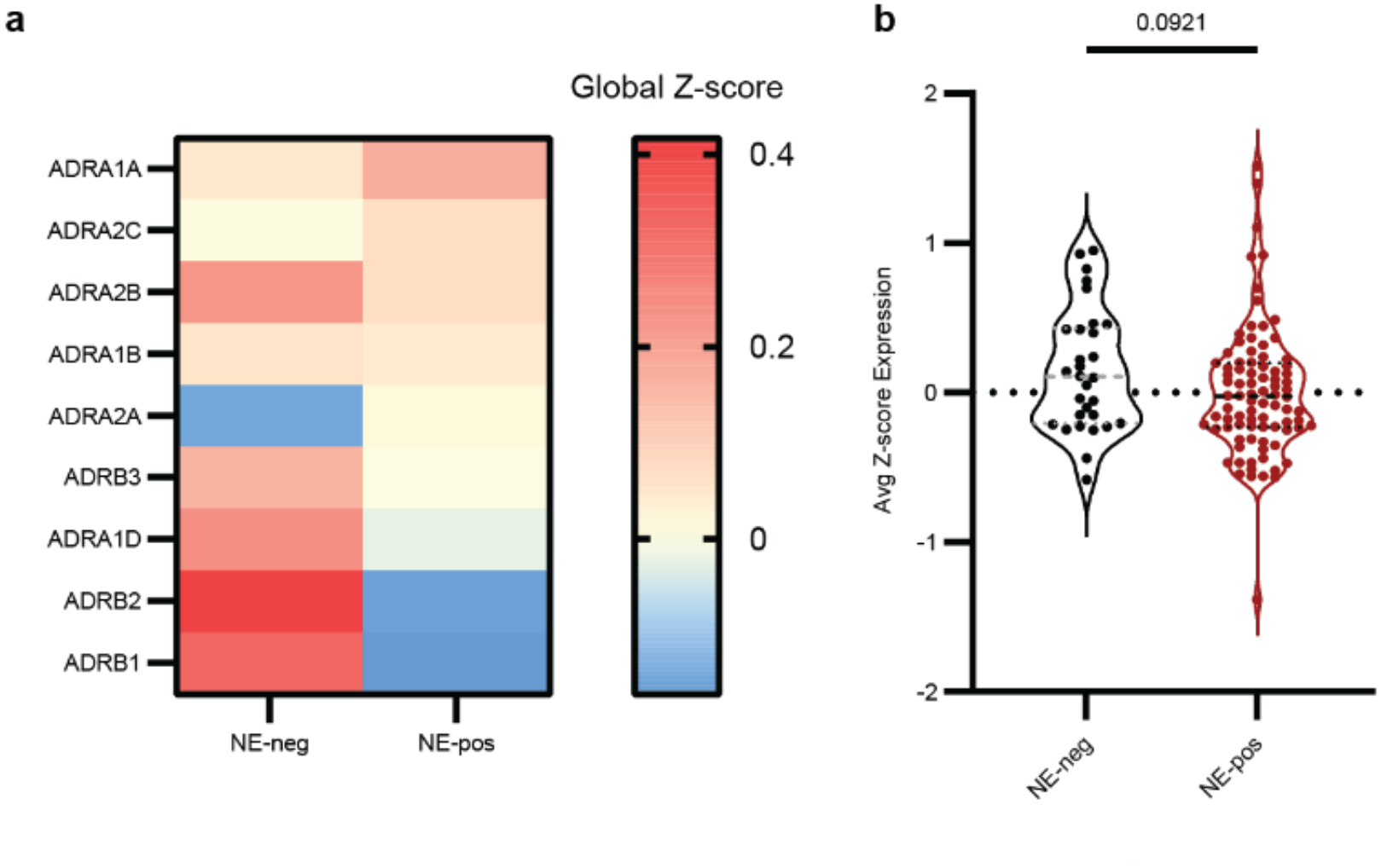
Neuroendocrine phenotype is not associated with adrenergic receptors. **a)** Heat map depicting adrenergic receptor subunit RNA expression comparing NE-negative vs. NE-positive SCLC cell lines, quantified by mean global z-score (n=30 NE-negative cell lines, 86 NE-positive cell lines). **b)** Comparison of RNA expression (global z-score) comparing NE-negative and NE-positive cell lines of all adrenergic receptor subunit expressions averaged per cell line (n=30 NE-negative cell lines, 86 NE-positive cell lines). Mann-Whitney-U test used in **b**.

**Supplementary Figure 8:**
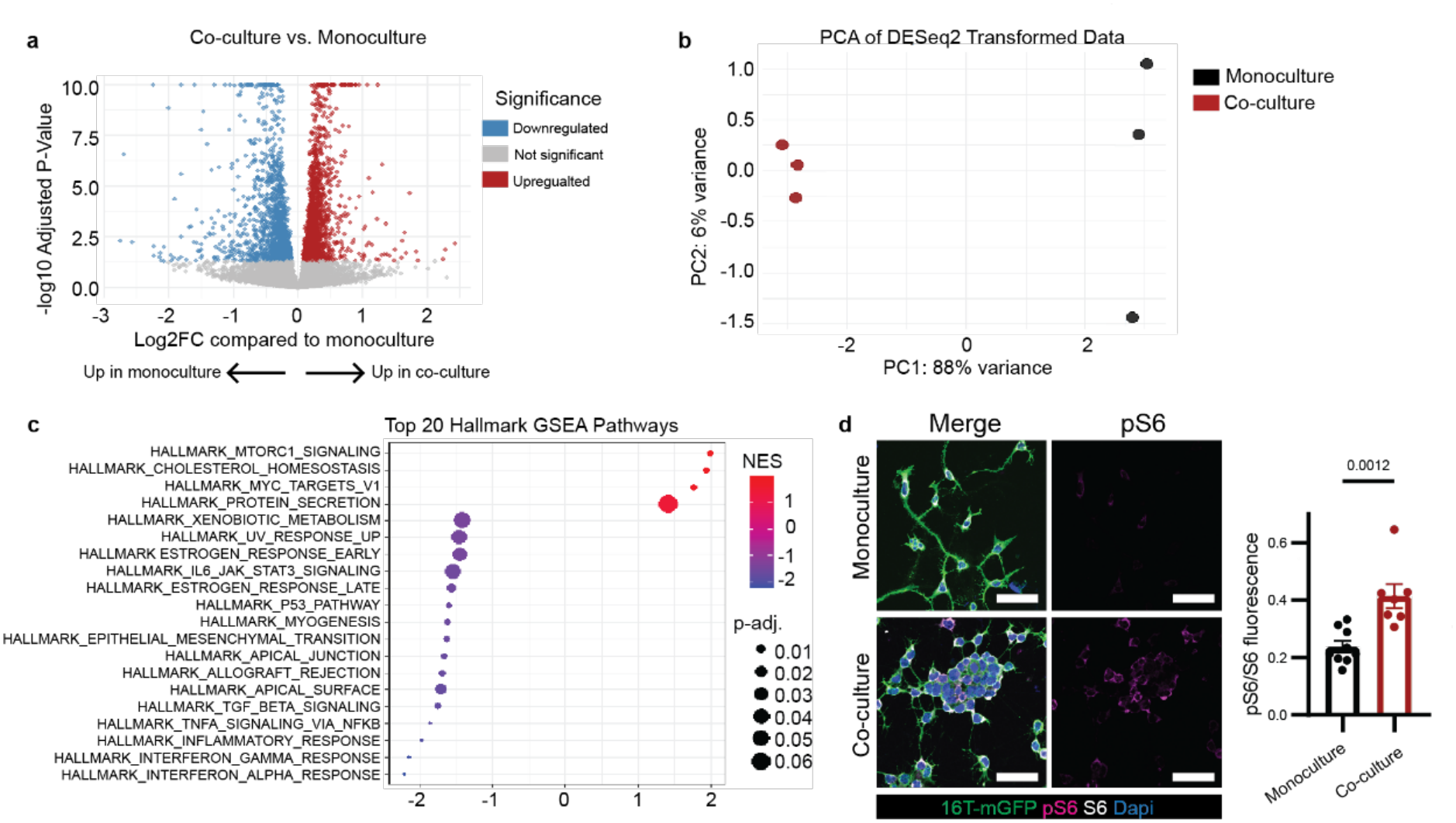
Co-culture of SCLC with cholinergic neurons shifts transcriptional state and drives mTORC1 signaling. **a)** Volcano plot from bulk RNA sequencing data comparing 16T cells in co-culture with cholinergic neurons vs. monoculture; positive log_2_ fold change are genes up in co-culture compared to monoculture. **b)** Principal component analysis (PCA) of monoculture and co-culture samples (n=3 replicates per condition). **c)** GSEA results depicting the top 20 pathways (by p. adjusted value) up in co-culture compared to monoculture conditions, from MSigDB Hallmark Collection. **d)** Representative images and quantification of phospho-S6 (pS6, pink) protein abundance comparing between 16T cells in monoculture or co-culture, quantified by pS6 fluorescence normalized to total S6 fluorescence (GFP, green, pS6, pink; S6, white; scale bars = 50 μm) (n=9 monoculture well replicates, 7 co-culture replicates). Unpaired t-test used in **d**.

**Supplemental Figure 9:**
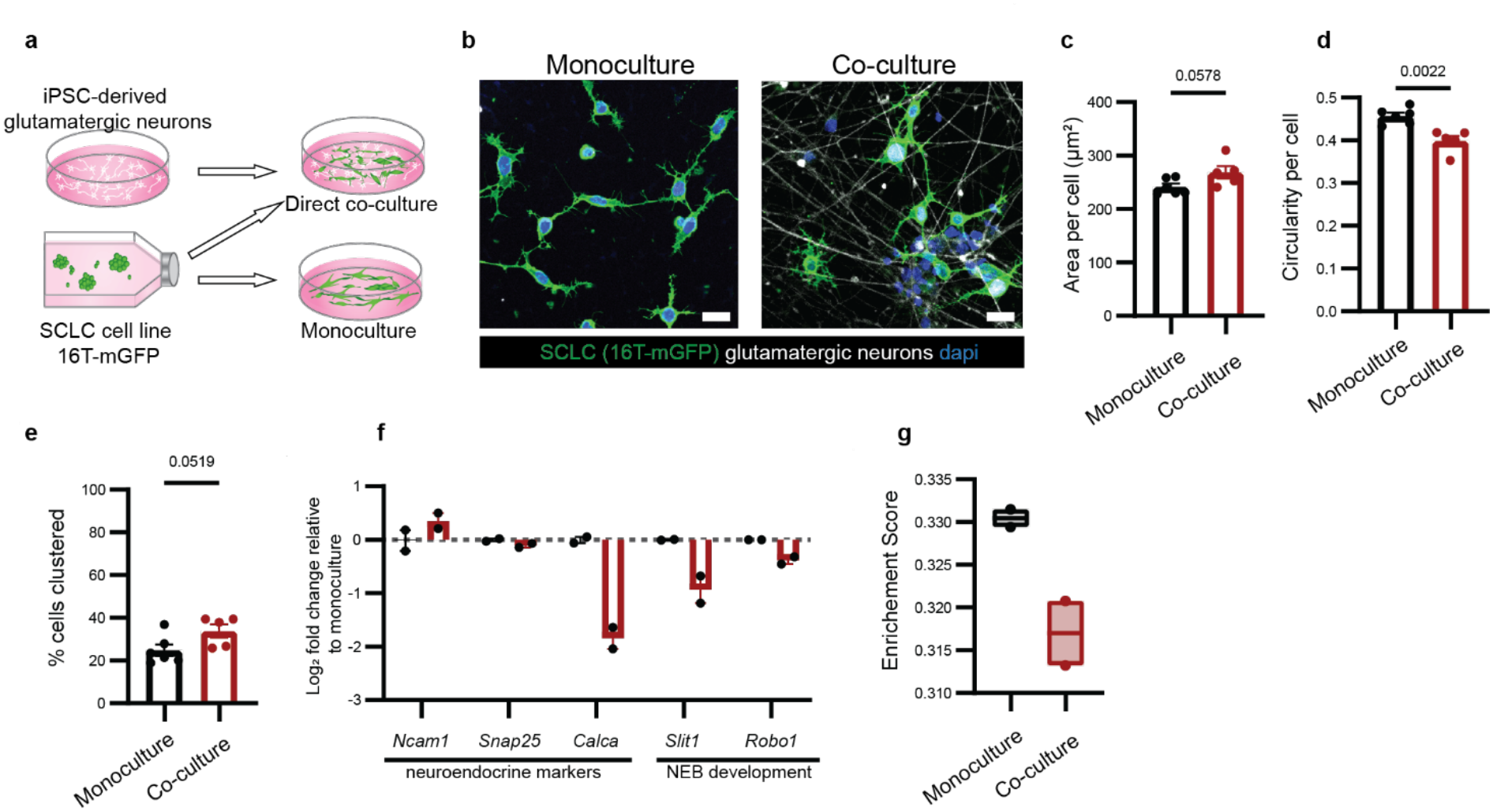
SCLC morphology and transcriptomic changes are specific to cholinergic neurons. **a**) Schematic of co-culture with iPSC-derived glutamatergic neurons. **b)** Representative images of SCLC (16T-GFP) cells in monoculture (left) or in co-culture with iPSC-derived glutamatergic neurons (GFP, green; βIII-tubulin, white; scale bars = 20 μm). **c-e)** 16T cell morphology between monoculture and co-culture with neurons: **c)** area per cell (μm^2^), **d)** circularity per cell, **e)** percentage of cells clustered (<15 μm between the center of two 16T cell nuclei; n=6 monoculture wells, n=5 co-culture wells). **f)** Comparison of multiple neuroendocrine gene expression between monoculture and co-cultured SCLC cells, quantified by log_2_ fold change to monoculture. **e**) Enrichment score of neuroendocrine signature comparing monoculture and co-cultured SCLC cells, quantified by singscore enrichment score. Unpaired t-test used in **c-e**.

**Supplemental Figure 10:**
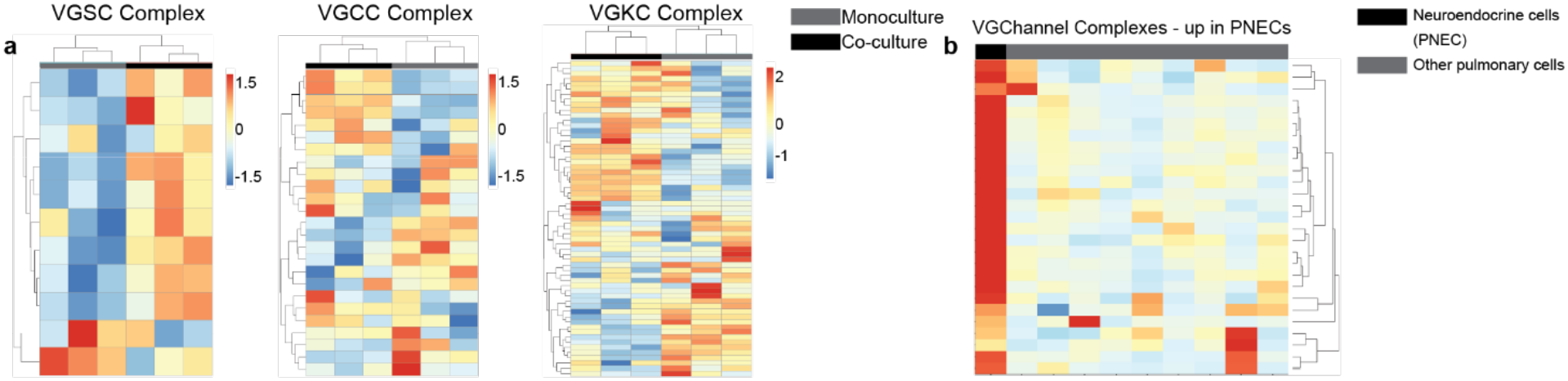
Voltage-gated ion channel expression in SCLC cells co-cultured with cholinergic neurons and in pulmonary neuroendocrine cells. **a)** Heat maps depicting normalized expression of voltage-gated channel complex subunits within SCLC (16T) cells in monoculture or co-culture with iPSC-derived cholinergic neurons (n=3 replicates per condition). **b)** Heat map depicting specific voltage-gated channel complex subunits which are upregulated in neuroendocrine cells compared to other pulmonary cells (data analyzed from GSE252735).

**Supplemental Figure 11:**
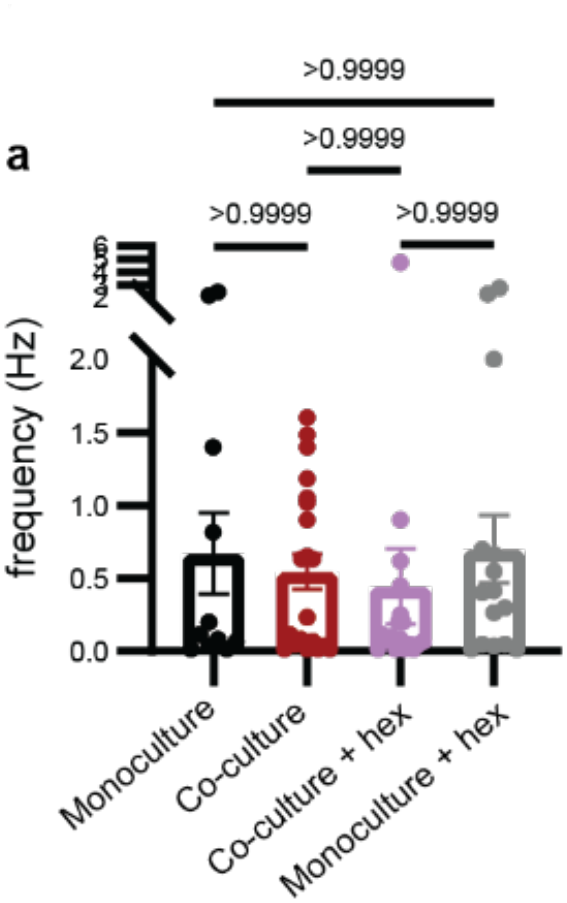
No change in event frequency between SCLC cells co-cultured with cholinergic neurons compared to monocultured cells. a) Comparison of frequency of events as measured by Hz, between 16T cells in monoculture, co-culture with neurons, co-culture + hex, and monoculture + hex. Kruskal-Wallis with Dunn’s multiple comparisons test used in **a**.

**Supplemental Figure 12:**
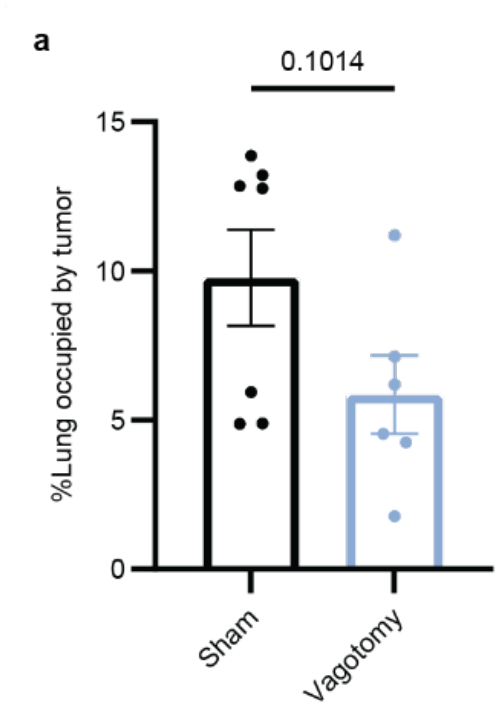
Minimal effect of vagotomy on tumor burden after tumor initiation. **a)** Comparison of tumor burden between sham-treated and vagotomized animals, quantified by percentage of lung occupied by tumor (n=7 sham-treated animals, n=6 vagotomized animals). Mann-Whitney-U test used in **a**.

**Supplemental Figure 13:**
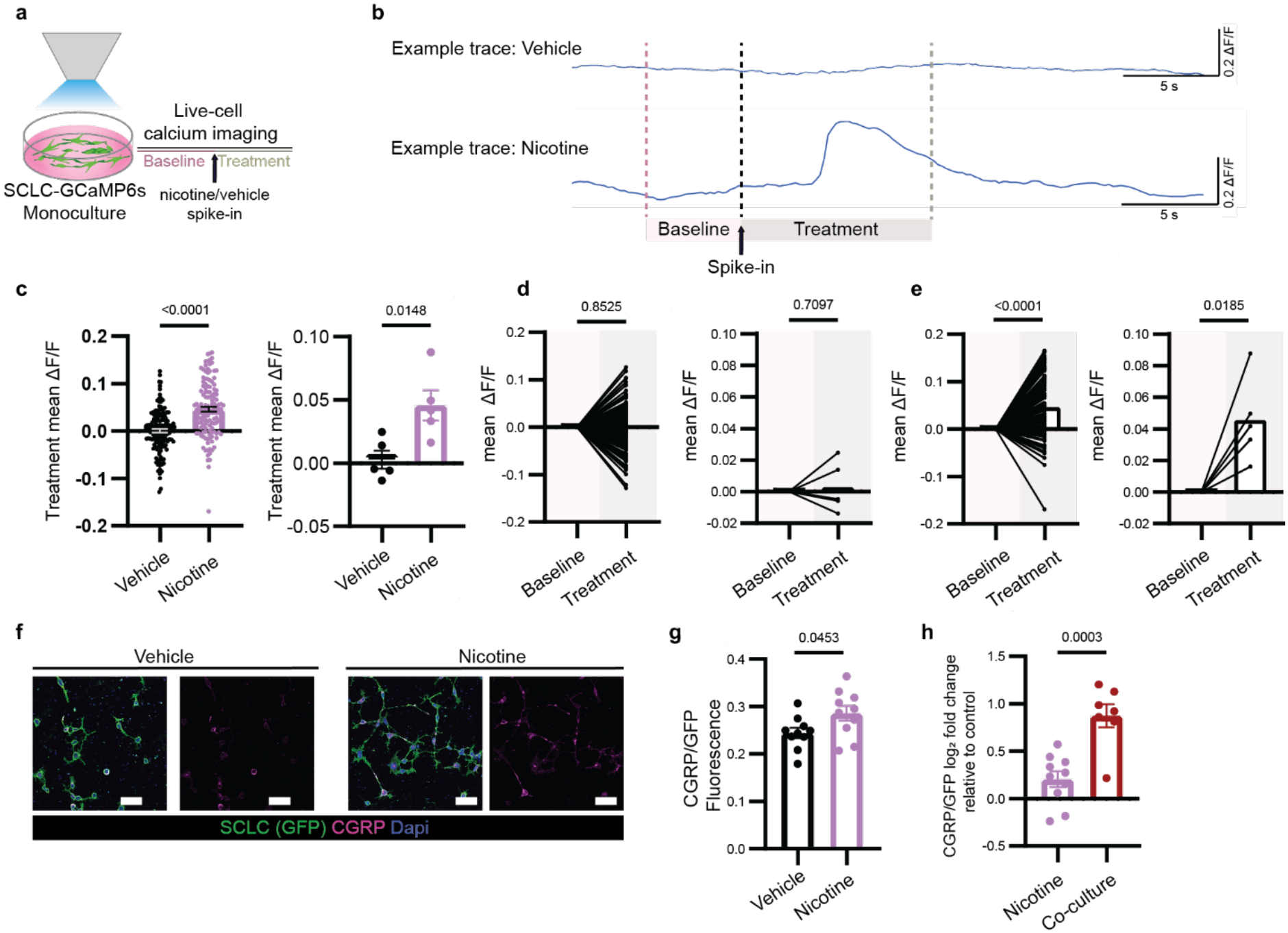
nAChR activity drives calcium response and CGRP expression in SCLC. **a)** Schematic depicting nicotine treatment during live-cell calcium imaging of 16T-GCaMP6s. **b)** Representative trace of 16T-GCaMP6s calcium transient in response to vehicle (aCSF) or nicotine spike-in (10 μM in aCSF); pink section represents baseline period (prior to spike-in) and beige section represents the treatment period (post spike-in). Scale bars = 0.2 ΔF/F (y-axis) and 5 seconds (x-axis). **c)** Quantification of GCaMP6 response to vehicle or nicotine spike-in, quantified by treatment mean ΔF/F; data shown per cell (left) and per well (right) (n=150 cells analyzed from 5 vehicle-treated wells, n=130 cells analyzed from 5 nicotine-treated wells). **d)** Quantification of calcium response per cell within vehicle-treated condition (aCSF), comparing baseline (pre-treatment) and post-treatment, quantified by mean ΔF/F; data shown per cell (left) and averaged per well (right) (n=150 cells analyzed from 5 well replicates). **e)** s in **b**, but for nicotine treatment (10 μM in aCSF) (n=130 cells analyzed from 5 well replicates). **f)** Representative images of CGRP protein (pink) in 16T-mGFP (green) monocultured cells exposed to either vehicle or nicotine (10 uM) (scale bars = 50 μm). **g)** CGRP protein abundance compared between 16T cells treated with vehicle or nicotine, quantified by CGRP fluorescence normalized to GFP fluorescence per cell (n= 10 wells per condition). **h)** Average fold-change in CGRP protein expression in 16T cells comparing vehicle to nicotine treatment (purple bar) and monoculture to co-culture with neurons (red bar), quantified by log_2_ fold change. Unpaired t-test used for **c** (both graphs), **g**, and **h**. Paired t-test used in **d** and **e**.

## Methods

### Mice and housing conditions

All *in vivo* experiments were conducted in accordance with protocols approved by the Brigham and Women’s Hospital Institutional Animal Care and Use Committee (IACUC). Animals were housed according to the standard guidelines with free access to food and water in a 12 h light:12 h dark cycle.

For vagotomy, hexamethonium bromide, nicotine, and histology experiments, both male and female *Trp53^fl/fl^, Rb1^fl/fl^, p130^fl/fl^*, luciferase (luc) expressing (*RPR2*) mice originally from the lab of Julien Sage were used as previously described^13^. Additionally for lung histology experiments, both male and female *Trp53^fl/fl^, Rb1^fl/fl^, p130^fl/fl^* x R26^mTmG^ (*RPR2*-*mTmG*) were used. For lung tumor experiments, animals were euthanized when they exhibited signs of sickness behavior (dyspnea, abnormal gait or posturing, ill-groomed fur, etc.) or lost >15% of body weight. In these animals, lung tumors form spontaneously after intratracheal administration of Adeno-CMV Cre (University of Iowa Vector Core, Iowa city, Iowa) or Adeno-CGRP Cre (University of Iowa Vector Core, Iowa city, Iowa) between 6-11 weeks of age.

### Intratracheal injections

Mice were anesthetized with 90-200 mg/kg ketamine and 10 mg/kg xylazine by intraperitoneal injection. Adeno-CMV Cre (University of Iowa Vector Core, Iowa city, Iowa) was diluted 1 uL virus with 59 μL DMEM + CaCl2. Adeno-CGRP Cre (University of Iowa Vector Core, Iowa city, Iowa) was diluted 10 μL virus with 50 μL DMEM + CaCl2. 60 uL of the virus was injected per mouse using a 22G catheter. Mice were recovered in the prone position on a heating pad.

### Pharmacological treatments *in vivo*

#### Hexamethonium bromide treatment

*RPR2*-Luc mice were intratracheally administered adeno-CGRP-Cre at ∼8 weeks of age. One-month post viral administration, mice were split into either treatment (hexamethonium-bromide) or control (vehicle only; 10% DMSO, 40% PEG300, 5% Tween-80, 45% saline). Hexamethonium-bromide (Millipore Sigma, H0879) was dissolved in vehicle at 3 mg/mL and administered by intraperitoneal (IP) injection at 15 mg/kg. Mice were dosed 5x/week for two months. Mice were weighed weekly and observed for body score and weight to identify any potential toxicity.

### Nicotine treatment

*RPR2*-Luc mice were intratracheally administered adeno-CGRP-Cre at ∼8 weeks of age. One-month post viral administration, mice were split into either treatment (40 mg/mL nicotine (Alamone Biolabs, N-175) dissolved in water) or control (water). Mice were exposed to aerosolized nicotine/water for 12 minutes per session. For the first month, mice received treatment once daily, 5x/week. After one month, treatment was reduced to once daily, 3x/week. Mice were sacrificed 2.5 months after treatment began (3.5 months after trach). All mice were used for tumor burden analysis (10 vehicle-treated, 11 nicotine-treated), and a subset of these mice (3 vehicle-treated, 4 nicotine-tread) were also used for immunofluorescent analysis.

### Resiniferatoxin

*RPR2*-Luc mice were dosed subcutaneously with resiniferatoxin (Medchem Express, HY-N2333) or vehicle (10% DMSO, 5% tween-80 in PBS) at ∼4 weeks of age using the following dosing schema: Day 1: 30 μg/kg, Day 2: 70 μg/kg, Day 3: 100 μg/kg. On Day 1 and Day 4, mice were also dosed with Ethiqa XR (3.25 mg/kg), and meloxicam (5 mg/kg) Days 1-4. At 7-9 weeks of age, mice were then intratracheally administered adeno-CMV-Cre and sacrificed 5 months post viral administration.

### Unilateral cervical vagotomy

Adult animals (∼3 months) were anaesthetized with 1-4% isoflurane through a nose cone in a supine position. Skin of the ventral surface of the neck was shaved and aseptically prepared according to IACUC guidelines. Under a dissection microscope, a 1 cm midline skin incision was made, and salivary glands revealed were separated with blunt dissection to expose the airways. The right vagal nerve was then dissected from the carotid sheath and cut at the cervical level posterior to the pharyngeal branch. Sham animals underwent the same surgical procedure for blunt dissection of the vagus nerve but the latter was left intact. The animals were monitored till recovery from anesthesia for changes in heart rate and respiration.

### Whole lung clearing

*Trp53^f/f^;Rb1^f/f^;p130^f/f^;R26^mT/mG^*(*RPR2*-*mTmG*) mice were intratracheally injected with Adeno-CMV-Cre (University of Iowa Vector Core, Iowa City, Iowa) as described above between 9-11 weeks of age and sacrificed about 6 months after viral administration. Following perfusion, PFA was administered through the trachea to inflate the lungs and whole lungs were drop-fixed in 4% PFA in PBS overnight. Lungs were then switched to 0.02% sodium azide solution and sent to Life Canvas Technologies (LCT) (Cambridge, MA). Lungs were SHIELD post-fixed, cleared for 9 days with Clear+ delipidation buffer, batch labeled with SmartBatch+ with antibodies, index matched with EasyIndex (RI=1.52), and imaged with SmartSPIM at 3.6X magnification, 4 μm z-step and 1.8 μm xy pixel size. 3D lungs were reconstructed and analyzed using Arivis software.

The following primary antibodies were used: rabbit anti-βIII-tubulin (60 μg, abcam), rabbit anti-peripherin (45 μg, abcam), goat anti-GFP (60 μg, Encor). The following secondary antibodies were used: donkey anti-goat AF488 (Jackson Immuno) and donkey anti-rabbit SeTau-647 (Life Canvas Technologies).

### Perfusions and tissue processing

Animals were anesthetized with isoflurane using the one-drop method then transcardially perfused with 40 mL cold phosphate-buffered saline (PBS) with 10 U/mL heparin (Sigma Aldrich H3393-50KU) (except in the rare cases where animals died prior to perfusion and lungs were extracted post-mortem). Tissues (lungs, ganglia) were immediately extracted and drop-fixed fixed in 4% PFA in PBS overnight at 4°C, then transferred directly to 30% sucrose in PBS (or stored in 0.02% sodium azide in PBS until transfer to sucrose). Tissues were incubated in 30% sucrose for at least two days then flash-frozen in Tissue-Plus^TM^ O.C.T. compound (herein O.C.T., Fisher Scientific 23-730-571).

### Lung histology – H&E (pharmacological manipulation of cholinergic signaling)

Following perfusion and tissue processing as described above for whole lungs, the lungs were sectioned on a cryostat at 10 μm thickness directly onto microscope slides. Per lobe, 12 sections were collected, spaced ∼100 μm apart. Immediately following section adherence to the slide, the slide was frozen in the cryostat for ∼1 minute, then dipped in milli-Q (MQ) water and stored flat in a humidity chamber for ∼15 minutes until staining. For staining, slides were first incubated with 4% PFA in PBS for 8 minutes, washed in MQ water, then incubated with Mayer’s Hematoxylin solution (VWR 100504-404 and Fisher Scientific 22-110-639) for 5 minutes. Slides were then washed with MQ water, incubated with 0.1% Sodium Bicarbonate Bluing for one minute, washed, then incubated with 1% Eosin (VWR, 97061-034) for one minute, and washed again. From there, coverslips were placed on lung sections using mounting media (prolong-gold mounting medium, Thermo Fisher Scientific P36930) and glass coverslips.

#### H&E Imaging/Analysis

Lung sections were imaged using a Zeiss Axioscan 7 slide scanner. The number of tumors was determined per section, then averaged across all sections.

### Lung histology – H&E (Resiniferatoxin/TRPV1 ablation)

Following perfusion and tissue processing as described above for the right inferior lobe of the lung, the lungs were sectioned on a cryostat at 15 μm thickness directly onto microscope slides. Per lobe, 6-11 sections were collected, spaced ∼50-100 μm apart. Immediately following section adherence to the slide, the sections dried at room temperature until H&E staining. For staining, slides were incubated with Mayer’s Hematoxylin solution (VWR 100504-404 and Fisher Scientific 22-110-639) for 3 minutes. Then, slides were washed with MQ water, incubated with 0.1% Sodium Bicarbonate Bluing for one minute, washed, then incubated with 1% Eosin (VWR, 97061-034) for one minute, and washed again. Sections then fully dried at room temperature on the slide. From there, coverslips were placed on lung sections using mounting media (prolong-gold mounting medium (Thermo Fisher Scientific P36930) and glass coverslips.

#### Imaging/analysis

Lung sections were imaged using an Olympus VS200 slide-scanner and analyzed using QuPath for percentage of lung area occupied by tumor.

### Lung histology - immunofluorescent staining

#### Floating sections

Following perfusion and tissue processing as described above for either the entire lung or one lobe, the lungs were sectioned on a cryostat at 100 μm thickness. Sections were directly placed into sectioning solution (25% glycerin 30% ethylene glycol 22.5% water 22.5% 2M phosphate buffer (5.25 g Na_2_H_2_PO_4_, 21.9g Na_2_HPO_4_ in 1L DI H_2_O)). Lung sections were washed with phosphate-buffered saline + 0.1% triton-X 100 (PBST) then blocked with 0.3% Triton-X-100, 3% normal donkey serum (NDS) in PBS at room temperature, shaking. Following blocking, sections were incubated in primary antibodies (diluted in 0.3% Triton-X-100, 1% normal donkey serum (NDS, SouthernBiotech) in PBS) overnight, shaking at 4°C. The next day, sections were washed with PBST, then incubated in secondary antibody for 2-3 hours at room temperature, shaking. Sections were then washed with PBST, followed by PBS. Next, sections were incubated in Dapi solution in PBS (2 Dapi drops per mL NucBlue Fixed Cell ReadyProbes Reagent, Cell Signaling Technologies) for 20 minutes at room temperature, shaking. Sections were then washed again with PBS. Finally, sections were put into 0.02% sodium-azide in PBS, then mounted onto microscope slides and covered with prolong-gold mounting medium (Thermo Fisher Scientific) and glass coverslips.

#### On-slide

For on-slide staining of lung tissue, at the same time as sections were collected for H&E (see H&E methods), sections were also collected for immunofluorescent staining (10 μm sections spaced ∼100 μm apart) and immediately flash frozen on dry ice following adherence to slide. For on-slide DRG staining, DRGs were dissected from mice for processing as described above and cryosectioned at 15 μm. Slides were stored in −80°C until use, then ∼1 hour prior to staining, slides were transferred to −20°C. Upon thawing, tissue sections were fixed with 4% PFA in PBS directly on the slide. Slides were washed with PBS, then PBST (PBS with 0.1% triton-X 100). Sections were then blocked at room temp in a closed humidity chamber with 0.3% Triton-X-100, 3% normal donkey serum (NDS, SouthernBiotech) in PBS. After blocking, sections were incubated in primary antibody (diluted in 0.3% Triton-X-100, 1% NDS in PBS) in a closed humidity chamber at 4°C overnight. The next day, sections were washed with PBST and incubated in secondary antibody (diluted in 0.3% Triton-X-100, 1% NDS in PBS) in a closed humidity chamber at room temperature. Following secondary antibody, the sections were washed with PBST, then PBS, then incubated with Dapi solution in PBS (2 Dapi drops per mL NucBlue Fixed Cell ReadyProbes Reagent, Cell Signaling Technologies) for 20 minutes at room temperature. The sections were then washed with PBS and 0.02% sodium-azide in PBS. Excess liquid was removed from the slides and a glass coverslip was mounted on the slides using prolong-gold mounting medium (Thermo Fisher Scientific).

The following primary antibodies were used: rabbit anti-βIII-tubulin (abcam, 1:500), guinea pig anti-VAChT (Synaptic Systems, 1:500), rat anti-ki67 (Thermofisher, 1:500), goat anti-CGRP (Thermofisher, 1:500), rabbit anti-CGRP (Cell Signaling Technologies, 1:500), rabbit anti-NCAM1 (Cell Signaling Technologies), guinea pig anti-VR1 (TRPV1) (Millipore Sigma, 1:100).

The following secondary antibodies were used (all used at 1:1000 dilution): donkey anti-goat 488 (abcam), donkey anti-mouse 647 (abcam), donkey anti-rabbit 647 (abcam), donkey anti-mouse 488 (abcam), donkey anti-rabbit 594 (abcam), donkey anti-goat 594 (abcam), donkey anti-goat 488 (abcam), donkey anti-rat 594 (abcam), donkey anti-rabbit 488 (Jackson Immuno Research Laboratories), donkey anti-guinea pig 647 (Thermofisher), donkey anti-rat 755 (Thermofisher).

### Tissue Immunofluorescence - imaging/analyses

#### Neurite morphology of tumor-burdened airways

Analysis was performed on immunofluorescent images taken using the Zeiss LSM710 confocal. Z-stack images were taken of large airway sections in which part contained a tumor. Three airways were analyzed per mouse (n = 4 mice). Using Fiji, a max intensity image was generated per airway, and ROI drawn around the tumor-burdened region and the tumor-free region of the airway, and the non-ROI regions were removed. ROI regions of the image were then analyzed using semi-automatic nerve tracing in Arivis software. The length of the airway ROI was calculated in Fiji, and the total nerve branch points and total neurite length (in µm) was normalized to the airway length (in µm).

#### Dorsal root ganglia TRPV1 ablation

Confocal microscopy was used to image DRG sections at 20x using the Olympus FV3000 confocal and subsequent analysis was performed using Fiji to identify the percentage of TRPV1+/βIII-tubulin+ cell bodies.

#### NEB size

Lungs were imaged at 40x on the Zeiss LSM710 confocal and Andor Dragonfly 600 Spinning Disk confocal, and NEBs were located and imaged using 1-3 µm Z-stacks. The total number of cells (CGRP+) were counted within each NEB, with a NEB being considered as 3+ cells bundled together.

#### GFP+ NEBs vs. GFP+ tumors in RPR2-mTmG mice

Lungs were analyzed from mice sacrificed at 5 months post intratracheal adeno-CGRP-cre administration. Lung sections were imaged at 40x on the Andor Dragonfly 600 Spinning Disk confocal, and NEBs/tumors were located and identified based on GFP+ expression. NEBs were defined as 3+ GFP+ cells clustered together that did not demonstrate Ki67 positivity. Early/noninvasive tumors were defined as being GFP+ Ki67+ cell clusters which were restricted to the airway and were not invaded into the lung parenchyma. Invasive tumors were defined as being GFP+Ki67+ cell clusters which were growing into the lung parenchyma.

#### % Contacting Nerves

For NEBs and tumors, images were analyzed by looking at individual z-planes (1-3 µm apart) to determine whether PNEC/tumor cells came in direct contact with cholinergic (VAChT+) nerve fibers. Contact was considered < 2 µm distance away.

#### NEB/Tumor microenvironment

NEB/tumor-microenvironment was determined by first creating a max intensity projection (MIP) from z-scan images (1-3 µm z-steps), then generating an ROI around the NEB or tumor using only the GFP/CGRP channel. After ROI generation, to quantify the total length of nerve fibers within the NEB niche, VAChT+ nerve fibers were manually traced within the NEB ROI only, and the total length of all nerve fibers within the ROI was totaled. To calculate the percentage of NEB area occupied by nerve fibers, the “analyze particles” tool was used in Fiji.

#### Cell culture

The murine 16T SCLC cell line previously utilized^13^ was derived from individual primary tumors from the lungs of Rb/p53 DKO mice^19^. These cells were cultured as neurospheres (unless otherwise stated) in DMEM (Fisher Scientific) with 10% fetal bovine serum (FBS) 1% glutamax (Thermo Fisher Scientific) 1% antibiotic-antimycotic (Thermo Fisher Scientific). The spheres were dissociated with TrypLE (Fisher Scientific) for seeding of experiments and for passaging. Human H446 SCLC was acquired from Julien Sage, and were originally purchased from ATCC. Cell identities were validated by Genetica DNA Laboratories using STR analysis. H446 were cultured as adherent cells in RPMI 10% FBS 1% glutamax (Thermo Fisher Scientific) 1% antibiotic-antimycotic (Thermo Fisher Scientific). The previously described murine 1014 cell line was derived from primary tumors from the lungs of a CRISPR-based SCLC GEMM which drives loss of *Rb1, p53*, and *Rbl2*, and were a generous gift from the lab of Matthew Oser (Dana Farber Cancer Institute)^77^. 1014 cells were cultured as floating cells (unless otherwise stated) in RPMI 10% FBS 1% penicillin-streptomycin (Life Technologies) 10 nM hydrocortisone (Millipore Sigma) 10 nM beta-estradiol (Sigma Aldrich) 1x insulin-transferrin-selenium (ITS) (Thermo Fisher Scientific).

#### iPSC-derived cholinergic neurons

Neurons were purchased from Ricoh Bioscienes, formerly Elixirgen (healthy donors CW50065, CW50023), according to the company’s provided protocol. Neurons were stored in liquid nitrogen until use, then thawed in a 37°C water bath and immediately resuspended dropwise with 2-5 mL N1 media (1:1 Neurobasal media (Thermo Fisher Scientific) and DMEM-F12 (Fisher Scientific) with 0.5% glutamax (Thermo Fisher Scientific) 1% penicillin-streptomycin (Life Technologies) 3% Component N1 (Ricoh) Biosciences). Cells were spun at 200 xg for 4 minutes, supernatant removed, and cells resuspended in 1 mL iN1(AP) media (N1 media 0.1% Component A (Ricoh Biosciences), 0.05% Component P (Ricoh Biosciences), 0.1% 10 mM dihydrochloride (RHO/ROCK Inhibitor, Stemcell Technologies). Wells or glass coverslips were pre-treated with Poly-L-Lysine (Millipore Sigma) and 10-20 µg/mL mouse laminin (R&D Systems). Neurons were plated in iN1(AP) media (see above) at the following concentrations: 1 x 10^4^ in 96-well plate, 5 x 10^4^ in 48-well plate, 1 x 10^5^ in 24-well plate. The day after plating (Day 1), the media was changed without rock inhibitor, followed by a half media change on Day 3. On Day 4, media was changed into iN Feeding Media (Neurobasal media (Thermo Fisher Scientific) 1% glutamax (Thermo Fisher Scientific) 0.3% Dextrose (Thermo Fisher) 0.5% MEM Non-Essential Amino Acids Solution (Thermo Fisher Scientific) 0.1% GDNF, BDNF, CNTF (all Peprotech), 2% B27 (Abcam)) with 0.05% Component P (Ricoh Biosciences). Half media changes were done every 2-3 days, removing Component P between Day 4-10. At least two full media changes without Component P were done prior to co-culture experiments to fully remove Component P. Co-culture experiments were performed between Days 21-30.

#### Electrophysiology

For recordings, 8 mm coverslips were transferred to a recording chamber where they were continuously perfused with 34°C artificial cerebrospinal fluid (aCSF) containing (in mM): 126 NaCl, 10 glucose, 2 MgCl_2_, 2 CaCl_2_, 2.5 KCl, 1.25 NaH_2_PO_4_, 26 NaHCO_3_, 1.5 Na-pyruvate, 1 L-glutamine (300 – 310 mOsm) at a flow rate of ∼1 mL/min. aCSF was continuously saturated with 95% O_2_/5% CO_2_ and temperature was maintained using an in-line heater (Warner Instruments). Data were acquired at 10 kHz using a MultiClamp 700B amplifier and a Digidata 1550B digitizer (Molecular Devices). Recording pipettes were fabricated from borosilicate glass (WPI), pulled for a tip resistance of 5-15 MΩ, and backfilled with an internal solution containing (in mM): 130 K-gluconate, 10 KCl, 10 HEPES, 4 NaCl, 0.1 EGTA, 2 Mg-ATP, 0.3 Na-GTP (7.25 pH, 280 – 290 mOsm/L H_2_O). Whole-cell current clamp recordings were established by rupturing the membrane using negative pressure following the formation of a gigaohm seal and were collected in bridge mode (I=0). During break-in, cells were held at a −60 mV without liquid junction potential (LJP) correction. LJP correction was not applied to the membrane voltage; however, solution calculations estimate the LJP to be 14.681 mV (LJPcalc). Analyses were performed using custom, open-source software.

### Co-culture of SCLC cells with iPSC-derived cholinergic neurons

Neurons were cultured as described above. SCLC cells were dissociated (from neurospheres or plate adherence) using TrypLE (Fisher Scientific) into iN feeding media (see above). 16T and 1014 cells were co-cultured at a 3:5 ratio of SCLC:neurons, and H446 cells were co-cultured at a 1.5:5 ratio of SCLC:neurons (due to larger size of these cells). For morphology and protein expression assays, cells were fixed after 48 hours of mono/co-culture with 4% PFA in PBS, then processed for immunofluorescent staining. For proliferation assay, cells were fixed after 24 hours of mono/co-culture in the same manner. Calcium imaging and sequencing experiments were performed after 48 hours of mono/co-culture as described below. Electrophysiology of SCLC cells was performed 48-96 hours after mono/co-culture as described below.

### SCLC co-culture with iPSC-derived glutamatergic neurons

Coverslips were coated with Poly-L-lysine and 20 μg/mL mouse laminin. Frozen Day 4 iPSC-derived glutamatergic neurons were obtained from the Neurohub at Brigham and Women’s Hospital (https://neurohub.bwh.harvard.edu/). Neurons were plated at 5 x 10^4^ cells/well as previously used^13^. Neurons were plated in iN Feeding Media (as described above above) with 0.05% 10mg/mL puromycin (InvivoGen) and 0.001% doxycycline and 0.1% 10 mM dihydrochloride (RHO/ROCK Inhibitor, Stemcell Technologies). The next day, the media was changed to remove rock inhibitor and doxycycline from the media. Half media changes were performed every 2-3 days until Day 10, at which point the media was changed to remove puromycin. An additional full media change was done 2 days later. On Neuron Day 17, 3 x 10^4^ 16T-mGFP cells were co-cultured or monocultured (as described above). Cells were fixed after 24 hours of culture with 4% PFA in PBS and processed for immunofluorescent staining (as described below).

### Nicotine treatment for immunofluorescent staining *in vitro*

Cells were cultured and plated according to the methods above (plated in iN feeding media). 6K cells were plated in 96-well glass bottom plates (pre-treated with poly-L-lysine and 10 µg/mL mouse laminin). Nicotine (Sigma 36733) was made fresh and diluted with aCSF (see recipe above) to 10 mM. At the time of plating, nicotine was added to the cultures for a working dilution of 10 µM. An equal volume of aCSF was added to control wells. The next day, nicotine was spiked into wells for a working dilution of 10 µM. An equal volume of aCSF was added to control wells. At 48 hours after plating, the cells were fixed with 4% PFA in PBS and processed for immunofluorescence staining (see below).

### Immunofluorescent staining of cells *in vitro*

Following fixation, cells were permeabilized with 0.5% triton-X-100 (Thermo Fisher Scientific) in PBS for 20 minutes, then blocked with 0.3% Triton-X-100, 3% normal donkey serum (NDS, SouthernBiotech) for a minimum of 45 minutes at room temperature, or at 4°C overnight. The cells were then washed with 3% bovine serum albumin (BSA, Fisher Scientific) in PBS, and incubated in primary antibody (1:500 diluted in 0.3% Triton-X-100, 1% NDS in PBS) at 4°C overnight. The next day, cells were washed with 3% BSA in PBS and incubated in secondary antibody (1:1000 diluted in 0.3% Triton-X-100, 1% NDS in PBS) for a minimum of 45 minutes at room temperature. The cells were washed with 3% BSA in PBS, then incubated with Dapi solution in PBS (2 Dapi drops per mL NucBlue Fixed Cell ReadyProbes Reagent, Cell Signaling Technologies) for 20 minutes at room temperature. The cells were then washed with PBS and 0.02% sodium-azide in PBS. In glass-bottom well-plates, enough mounting media (prolong gold, Thermo Fisher Scientific) was added to cover the bottom of the well. In well-plates with glass coverslips, coverslips were removed from the wells and mounted on slides with prolong gold mounting media.

For iPSC-derived glutamatergic neurons co-cultured with 16T, cells were processed for staining as described above, with the following changes: both primary and secondary antibodies were diluted in 1% NDS in PBS, and coverslips were mounted on slides using prolong gold mounting media with dapi rather than dapi staining.

The following primary antibodies were used (all 1:500 dilution): chicken anti-GFP (Abcam, Aves Labs), rabbit anti-CGRP (Cell Signaling Technologies), mouse anti-neurofilament (Abcam), rabbit anti-neurofilament-L (Cell Signaling Technologies), chicken anti-neurofilament (abcam), rabbit anti-βIII-tubulin (abcam, 1:500), guinea pig anti-VAChT (Synaptic Systems, 1:500), rabbit anti-peripherin (abcam), mouse anti-ChAT (Sigma).

The following secondary antibodies were used (all 1:1000 dilution): donkey anti-chicken 488 (Jackson Immunoresearch), donkey anti-rabbit 594, 647, 488 (Abcam), donkey anti-mouse 647, 594 (Jackson Immunoresearch), donkey anti-rabbit 647 (Abcam), donkey anti-guinea pig 647 (Thermofisher).

### Image analysis of *in vitro* experiments

Cells were imaged at 20-40x on the Zeiss LSM710 confocal and Olympus FV3000 confocal, and analyzed using Fiji according to the methods below:

#### Protein Expression

ROIs were drawn around cells according to the GFP channel only. The background was subtracted from all channels using rolling ball radius, 50 pixels. The mean fluorescence was generated per cell ROI for both the GFP and protein of interest channels (i. e. CGRP, pS6, etc.), and the ratio of protein of interest/GFP mean fluorescence was calculated per cell. Cells were averaged per well. A minimum of 20 cells were analyzed per replicate.

#### Morphology

Using the same ROIs as generated above, the circularity (*4pi(area/perimeter*^2^) and area (µm^2^) were calculated using Fiji (https://imagej.net/ij/plugins/circularity.html) per cell. Cell measurements were averaged per well. A minimum of 20 cells were analyzed per replicate.

#### Clustering

ROIs were drawn around every SCLC cell nucleus within an image. A custom Fiji macro was used to calculate the minimum distance from the center of one ROI to the center of the nearest ROI (nearest neighbor). Using an example cluster of cells, a cutoff was determined of <15 µm to be considered “clustered”, and the percentage of cells which were within 15 µM to their nearest neighbor (considered clustered) was calculated per well.

### Proliferation assay *in vitro*

16T-mGFP cells were either monocultured or co-cultured as described above for 24 hours. At the time of plating, 10 mM EdU was spiked in at a concentration of 1:1000 (for 10 µM working dilution). At 24 hours, the wells were fixed and processed for immunofluorescent staining as described above, including processing with the Click-iT™ EdU Cell Proliferation Kit (Thermo Fisher Scientific C10339). Eight images were taken per well using the Zeiss LSM710 confocal and Zeiss LSM880 microscope, and the percentage of proliferating cells (EdU positive) was averaged per well.

### Electrophysiology of SCLC in coculture *in vitro*

Cell cultures were prepared as described above. Voltage-clamp recordings from SCLC cells were collected using the same solutions and hardware as recordings from cholinergic neurons, except for recording configuration. Cells were held at a −60 mV without LJP correction. Slow baseline drift was removed by subtracting a running median computed over a 100 ms window. Hexamethonium bromide was diluted from salt in aCSF at a concentration of 100 μM. Putative spontaneous membrane currents were detected from 60 s recordings using a threshold of 5 times the baseline noise, estimated as the median absolute deviation scaled to a Gaussian standard deviation. Detected events were visually inspected and rejected if they demonstrated characteristic noise properties. Events that failed automated detection were occasionally added manually.

### Live-cell calcium imaging *in vitro*

#### Mono-/Co-culture spontaneous transients

16T-GCaMP6s cells were monocultured or co-cultured with iPSC-derived cholinergic neurons according to the methods above. 21 days after plating neurons, 16T-GCaMP6s cells were monocultured or co-cultured at 6 x 10^4^ cells/well. Two days later, cultures were switched to 1 mL freshly made, warmed aCSF (as above) two hours prior to imaging. ∼45 minutes prior to imaging, hexamethonium bromide (100 mM in aCSF, made fresh from powder) or vehicle was spiked in at 1:1000 for working dilution of 100 μM. Cells were then imaged for 3 minute increments on the Leica DMi8 widefield microscope. Images were acquired at ∼4.75 Hz. For analysis, videos were loaded into Fiji, and a max intensity projection (MIP) was generated. Cell ROIs were hand drawn, then opened within the original video. Fluorescence was calculated at each time point using the Fiji plug-in Time Series Analyzer. Calcium traces were generated using dF/F using the open-platform source Calcify (https://github.com/garrettscarpa/Calcify/releases).

#### Nicotine

16T-GCaMP6s cells were cultured as described above and plated in 96-well glass bottom (6 x 10^3^/well) in iN feeding media (see above). The next day, the media was replaced with warmed aCSF about 45 minutes prior to the start of imaging. Images were acquired at 5 Hz on the Leica DMi8 widefield microscope. Nicotine (Millipore Sigma 36733) or DMSO control was spiked into wells at 10 µM. As above, videos were loaded into Fiji for analysis. A custom python code was used to analyze the fluorescent data from Fiji, which included automatic identification and removal of outliers (within both baseline and treatment periods) using the ROUT method (Q = 1%) (7 outliers were removed) and the mean ΔF/F was calculated for the baseline and treatment periods.

### RNA Sequencing from co-culture experiments

16T-mGFP cells (1 x 10^6^) were monocultured or co-cultured with iPSC-derived cholinergic neurons (1.5 x 10^6^) for 48 hours. After 48 hours of co-culture, RNA was extracted using RNeasy Mini Kit (Qiagen). Raw paired-end RNA-seq reads were trimmed using Trimmomatic (v0.36) to remove Illumina adapter sequences. Read quality was assessed using FastQC. Trimmed reads were subsequently aligned to a combined human (hg38) and mouse (mm10) reference using BBSplit from the BBMap suite, with a k-mer length of 13. BBSplit was used to distinguish reads originating from human and mouse transcripts, and species-specific alignments were exported as SAM files for downstream analysis. Only reads that were assigned unambiguously to one species were kept for downstream analysis. After species-specific read separation using BBSplit, reads were aligned to their respective reference genomes using STAR (v2.5.3a) and gene-level counts were quantified using featureCounts. Following alignment, all analyses were performed in R. Extremely low expressing genes (less than 3 counts across 3 samples) were removed from analysis. Differential expression comparing monoculture and co-culture was performed on raw count matrices using DESeq2. Significantly dysregulated genes were determined by a p.adj value <0.05. Normalized counts were generated using DESeq2. Singscore was used to calculate neuroendocrine enrichment scores from normalized counts. fGSEA (nperm 10000) was used to calculate pathway enrichment scores and plot pathway enrichment using log_2_ fold change of co-culture compared to monoculture as the ranking metric. Hallmark pathways were obtained from MsigDBr for species Mus musculus. For Hallmark GSEA, parameters were used as follows: minimum pathway size of 15 and maximum pathway size of 500, with nperm 10000. The top 20 results according to p.adj value were plotted using ggplot. Differentially expressed genes were visualized using a volcano plot, which was generated from DESeq2 results and plotted using ggplot, with log_2_ Fold Change on the x axis and −log10 p.adj on the y axis. For principal component analysis (PCA), gene expression counts underwent variance stabilizing transformation using DESeq2 feature plotPCA, such that principal components were calculated based on the 500 most variable genes. PCA was visualized using ggplot, with the percentage of variance explained by the first two principal components used to label the plot axes. Heat maps were generated from scaled normalized counts using pheatmap function from the library pheatmap.

### Analysis of PNEC genes

Previously published single-cell RNA-seq count matrices from Schappe et al. (2024) were downloaded from the Gene Expression Omnibus (GSE252735) and reanalyzed using Seurat v4. The Ascl1 and Calca datasets were merged, and cells expressing fewer than 500 genes or containing 15% or more mitochondrial transcripts were excluded. Each dataset was independently normalized, and the top 3,000 variable features were selected for anchor-based integration using Seurat’s FindIntegrationAnchors and IntegrateData functions. The integrated data were scaled and subjected to principal component analysis (PCA). The first 40 principal components were used for dimensionality reduction with UMAP and t-SNE, followed by graph-based clustering at a resolution of 1. Cell clusters were manually reannotated based on the expression of canonical marker genes reported in the original publication. For neuroendocrine enrichment score, PNEC marker genes were obtained from this data using FindAllMarkers(). Genes that were significantly upregulated (< 0.05 p.adj and > 0.2 log_2_ Fold Change) were used for gene set.

### RNA sequencing from SCLC patient data

Data was downloaded from PRJCA006026, which included single-cell RNA sequencing from 11 SCLC patients with matched healthy adjacent lung tissue. Raw counts were normalized to transcripts per million (TPM). Patient samples which underwent neoadjuvant treatment were excluded from the analysis. Log_2_ fold change was calculated for SCLC in comparison to healthy adjacent tissue (excluding any tumor cells found in normal adjacent specimens). Statistical analysis between tumor and healthy adjacent tissue was performed using a Wilcoxon test and p-values adjusted for multiple testing using the Benjamini-Hochberg (BH) procedure.

### AChR gene module

The following genes were used to generate the AChR gene module analyzed in Figure S3: *Chrm1, Chrm2, Chrm3, Chrm4, Chrm5, Chrna1, Chrna2, Chrna3, Chrna4, Chrna5, Chrna6, Chrna7, Chrna9, Chrna10, Chrnb2, Chrnb4, Chrnd, Chrne, Chrng*.

### RNA sequencing from SCLC co-culture with glutamatergic neurons

Sequencing data was obtained and analyzed as described previously (Savchuk et al 2023, Biorxiv)^78^.

### Statistical analyses

Statistical tests were conducted using Prism v9.1.0 (GraphPad) software unless otherwise indicated. Gaussian distribution was confirmed by the Shapiro-Wilk normality test. For parametric data, unpaired two-tailed Student’s t-test or one-way ANOVA with Tukey’s post hoc tests to examine pairwise differences were used as indicated. Paired two-tailed Student’s t-tests were used in the case of same cell or same animal experiments (as in calcium imaging). For non-parametric data, a two-sided unpaired Mann-Whitney-U test was used or Kruskal-Wallis test with Dunn’s multiple comparisons.

## Data availability

RNA sequencing of SCLC cells isolated from neuronal co-cultures will be made available on Gene Expression Omnibus (GEO) prior to publication. All other data are available in the manuscript or from the corresponding author upon reasonable request. Source data will be uploaded with the final version of the manuscript.

## Code availability

Sources for all code will be uploaded to GitHub upon publication.

## Acknowledgements

Research reported in this publication was supported by the NIH (R00CA252001 and DP2CA290968), The Department of Defense Lung Cancer Research Program (LC220010), the Sontag Foundation, the McKnight Foundation, The Kinship Foundation, the Damon Runyon Foundation, The V Foundation, the Pew Foundation, and the Damon Runyon Cancer Research Foundation to H.S.V. R.A.D. was also funded by the Harvard Landry Cancer Consortium. We kindly thank Dr. Matthew Oser for providing SCLC cell lines and Julien Sage for providing genetically engineered mouse models of SCLC. We additionally thank the NeuroTechnology Studio at Brigham and Women’s Hospital Department of Neurology for equipment use.

## Author contributions

R.A.D. and H.S.V. designed experiments. R.A.D., E. S., G.S., M. T. conducted and analyzed experiments. R. A. D., S. B., and H. H. performed analysis of sequencing data. J. K., J. D., E. A., and M. P. contributed processing of cells and/or tissue for analysis. J. D. contributed to image analysis. K. G., H. C. F., and A. F. assisted with *in vivo* and *in vitro* experiments and provided analytical and conceptual support. R.A.D. and H.S.V. wrote the manuscript and H.S.V supervised all aspects of the work.

